# Modeling Trimethylamine N-oxide-Mediated Blood-Brain Barrier Capillary Degradation in Glioblastoma

**DOI:** 10.64898/2026.12.09.772611

**Authors:** Atharva Bir Dutta, Aarohi Bhattacharya, Sophia Baltz, Charu Gupta Kumar

**Affiliations:** Department of Bioengineering, The Grainger College of Engineering, University of Illinois Urbana-Champaign; Siebel School of Computing and Data Science, The Grainger College of Engineering, University of Illinois Urbana-Champaign

## Abstract

Glioblastoma (GBM) is a highly aggressive primary brain tumor that progressively disrupts cerebral microvascular and neurovascular-unit integrity. Trimethylamine N-oxide (TMAO) is modeled as a systemic metabolic modifier that may sensitize the neurovascular unit to tumor-associated oxidative, angiogenic, and inflammatory stress. Using a coupled ODE and two-dimensional Morpheus multicellular simulation and a systemic metabolite TMAO, we model ROS accumulation that impairs mitochondrial antioxidant defenses and mislocalizes AQP4 away from astrocyte end-feet, together with HIF-1*α*-dependent AQP1 upregulation in tumor cells. We also model production of edema and perivascular compression that destabilizes capillary structure of two complementary amplifying cascades that accelerate barrier failure. We model circRNA-miRNA-transcription-factor programs as a barrier-stabilizing counter-regulatory arm: the circRNA_001160/miR-195-5p/ETV1 and circ-USP1/miR-194-5p/FLI1 axes promote tight-junction expression and oppose VEGF-, MMP-, ROS-, and inflammatory barrier-damaging inputs. A second remodeling arm represents M2-like TAM-associated promotion in VEGF and MMP-2/MMP-9 activity, together with IL-33-associated immune/endothelial signaling that promotes barrier destabilization. Basement-membrane remodeling is included here as biological context rather than as an explicitly simulated structural state. We hypothesize that BBB/BTB state in GBM emerges from competition between barrier-destabilizing metabolic, angiogenic, oxidative, and immune-remodeling pathways; and barrier-stabilizing endothelial regulatory pathways. These results generate the testable hypothesis that altering systemic TMAO exposure may shift endothelial vulnerability to tumor-associated damage; experimental validation is required before dietary or microbiome-targeted intervention can be inferred.

## 1 Introduction

Glioblastoma multiforme (GBM) is among the most aggressive and lethal primary brain tumors in adults, defined not only by its rapid proliferation and resistance to conventional therapy, but by its systematic dismantling of the cerebrovascular architecture (Abikenari et al., 2025; Womeldorff et al., 2014). In the GBM microenvironment, polarized tumor-associated macrophages promote VEGF signaling and MMP-2/MMP-9 activity, contributing to basement-membrane degradation, while IL-33 further amplifies inflammatory and vascular remodeling. Pericytes are present in every vascularized tissue, including human brain. The pericyte-to-endothelial-cell ratio is highest at the BBB, at approximately 1:1, compared with approximately 1:2 in heart, 1:2.5 in kidney and 1:10 in liver (Park et al., 2016; Wu et al., 2026). These processes provide biological context for the endothelial barrier disruption examined in the present study.

Recent human in vitro BBB/BTB studies provide two complementary benchmarks for this manuscript. Mathew-Schmitt et al. established a human induced pluripotent stem cell-derived brain capillary endothelial-like cell (iBCEC) and GBM spheroid co-culture system in which U-87 MG and U-373 MG spheroids induced significant barrier breakdown, reduced transendothelial electrical resistance (TEER), and altered claudin-5, occludin, and Glucose Transporter 1 (GLUT1) localization; VEGF secretion from GBM spheroids was identified as a plausible driver of this disruption (Mathew-Schmitt et al., 2024). Sica et al. reported that patient-derived GSC secretomes can increase CLDN5 and TEER through signaling initiated by the receptor for advanced glycation end products (RAGE) and downstream ERK phosphorylation (pERK/ERK) (Sica et al., 2025). Therefore, the current model does not assume that GBM uniformly opens the BBB; rather, it treats the BBB/BTB as a heterogeneous and patient-specific endothelial state that can switch between tightening and disruption depending on tumor secretome composition, VEGF burden, extracellular vesicle cargo, inflammatory priming, and systemic TMAO exposure.

A central but underappreciated contributor to this systemic vulnerability is trimethylamine N-oxide (TMAO), a gut microbiome-derived metabolite whose circulating levels are shaped by the composition of the intestinal microbiota and by dietary intake of choline- and L-carnitine-rich foods such as red meat and shellfish (Fujisaka et al., 2023). Gut bacteria metabolize these precursors into trimethylamine (TMA), which is absorbed into hepatic portal circulation and oxidized in the liver to TMAO by flavin-containing monooxygenase 3 (FMO3) (Fujisaka et al., 2023). Once in systemic circulation, elevated TMAO induces vascular oxidative stress and endothelial dysfunction (Brunt et al., 2020) and directly suppresses expression of the tight junction proteins ZO-1 and claudin-5, compromising BBB integrity before tumor-intrinsic mechanisms have fully engaged (Liu et al., 2025). Although some experimental models report BBB passage of TMAO, the GBM metabolomics study cited here detected TMAO in plasma but not CSF; therefore, the present model treats central nervous system (CNS) TMAO exposure as a hypothesis rather than as a measured human-GBM concentration.

Within the tumor itself, the dominant initiating event is rapid cellular proliferation, which outpaces local oxygen and nutrient supply producing a progressively hypoxic core. Hypoxia stabilizes hypoxia-inducible factor 1-alpha (HIF-1*α*), driving transcription of a coordinated hypoxic gene response (Abikenari et al., 2025; Womeldorff et al., 2014). The most consequential outputs of this program are VEGF and angiopoietin-2 (ANGPT2), which together destabilize existing vessels and drive the formation of aberrant, poorly perfused neovascular networks (Tacchio et al., 2019). This VEGF/ANGPT2 axis directly erodes endothelial tight junction integrity and forces pericyte detachment, two of the earliest structural features of what we term the floppy capillary phenotype, defined in this model as the joint loss of pericyte coverage, tight-junction integrity below threshold, and basement-membrane integrity below threshold.

Concurrently, the non-coding RNA landscape of GBM undergoes a fundamental reorganization. Circular RNAs (circRNAs), which in healthy neural tissue serve homeostatic regulatory roles, are broadly dysregulated in GBM and repurposed as competitive endogenous RNAs (ceRNAs) (Singh et al., 2025). By harboring multiple miRNA response elements, circRNAs sequester tumor-suppressive miRNAs through sponge activity, relieving downstream oncogenic targets from post-transcriptional repression and positioning dysregulated circRNAs as both prognostic biomarkers and active drivers of malignancy (Wang et al., 2025). Critically, this oncogenic circRNA cargo is not confined to the tumor cell of origin. GBM cells package circRNAs into extracellular vesicles (EVs) that actively participate in tumor progression, invasion, and immune evasion (Katsushima et al., 2023). These tumor-derived EVs traverse the intact BBB via transcytosis through the endothelial recycling endocytic pathway (Morad et al., 2019), enabling widespread dissemination of circRNA-loaded vesicles across the brain microenvironment. Within endothelial cells, the circRNA_001160/miR-195-5p/ETV1 and circ-USP1/miR-194-5p/FLI1 axes are modeled as barrier-stabilizing programs: circRNA sponging reduces free repressive miRNA, increases ETV1 or FLI1, and thereby increases tight-junction protein expression (Gao et al., 2020; Li et al., 2019).

Together, these converging damages produce a tripartite destruction of the neurovascular unit. At the endothelial layer, barrier state reflects the balance between TJ-preserving circRNA–miRNA–transcription factor (TF)/RAGE pathways; and VEGF-, MMP-, ROS-, and inflammatory inputs that reduce junctional integrity. At the abluminal surface, ANGPT2 displaces pericytes from vessel walls, eliminating the contractile support that maintains microvascular tone. In mouse astrocyte studies, TMAO exposure was associated with ROS accumulation and inflammatory signaling; and as such concentrations and units differed across experimental systems with these exposures not directly equated with the normalized TMAO variable used in the present model.

We hypothesize that blood-brain/blood-tumor barrier state in GBM emerges from competition between barrier-destabilizing metabolic, angiogenic, oxidative, and immune-remodeling pathways, and barrier-stabilizing endothelial regulatory pathways. Specifically, systemic TMAO acts as an oxidative sensitizer that lowers the threshold at which hypoxia/VEGF-, ROS-, and TAM/MMP-driven injury overwhelms circRNA-miRNA-transcription-factor programs that preserve tight-junction expression, thereby promoting a transition from a relatively intact or drug-restrictive vascular state to a structurally degraded, permeable perivascular state.

## 2 Methodology

### 2.1 Overview of Modeling Approach

To investigate the multiscale dynamics of blood-brain barrier (BBB) degradation in glioblastoma multiforme (GBM), we developed a coupled computational framework integrating a system of ordinary differential equations (ODEs) with a two-dimensional agent-based spatial simulation implemented in Morpheus (Ji et al., 2022; Singh et al., 2025; Zhang et al., 2017).

### 2.2 Human BBB/BTB Benchmarking Strategy

The model was constrained against two recent human endothelial barrier systems. First, the iBCEC–GBM spheroid BTB system of Mathew-Schmitt et al. was used as the barrier-disruption benchmark, because GBM spheroid co-culture reduced TEER from approximately 1313 Ω cm^2^ to approximately 712–762 Ω cm^2^ and produced disrupted claudin-5/occludin localization (Mathew-Schmitt et al., 2024). Second, the hCMEC/D3 patient-derived GSC secretome system of Sica et al. was used as the barrier-tightening benchmark, because selected GSC secretomes increased TEER and CLDN5 through a RAGE-pERK/ERK-dependent mechanism (Sica et al., 2025). These two datasets were interpreted as opposite endothelial regimes in the same state-space: a disruptive VEGF/EV/MMP-dominated BTB state and a secretome-specific RAGE-CLDN5 tightening state. Accordingly, tight junction integrity was represented by a composite state variable

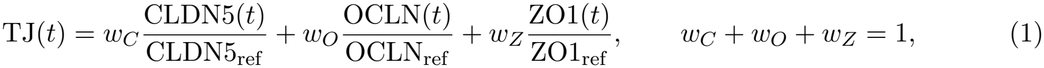

where CLDN5, OCLN, and ZO1 represent normalized claudin-5, occludin, and ZO-1 levels, and *w*_*C*_, *w*_*O*_, and *w*_*Z*_ are non-negative weights satisfying *w*_*C*_ + *w*_*O*_ + *w*_*Z*_ = 1. Functional permeability was coupled inversely to TJ(*t*) and to TEER by

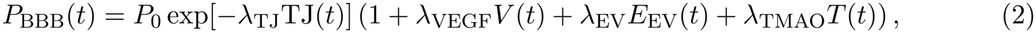

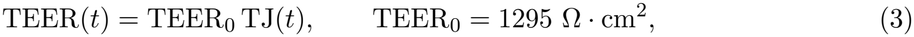

where *V* (*t*) is VEGF signaling, *E*_EV_(*t*) is extracellular vesicle burden, *T* (*t*) is TMAO exposure, MMP(*t*) is matrix metalloproteinase activity, and *R*(*t*) is ROS burden. The stabilizing arm does not appear explicitly in Eq. (2) because it acts on permeability only through TJ(*t*): circRNA–miRNA–transcription-factor and RAGE-dependent inputs raise claudin-5, occludin and ZO-1 through Eqs. (37)–(39), which enter Eq. (2) through the exponential term. The *λ* terms capture only those destabilizing effects not already represented in the tight-junction dynamics; their values and units are reported in Supplementary Table S1. The benchmark of Mathew-Schmitt et al. constrains the scale factor TEER_0_ in Eq. (3) and no further coefficient: it supplies two resistance values whose ratio is reproduced by TJ alone, so no separate VEGF-, MMP- or ROS-dependent attenuation of TEER is identifiable from it and none is introduced. Equation (3) is used only as a reduced benchmarking relation for the RAGE–CLDN5 branch; the full simulations use the resolved tight-junction equations (37)–(39). This explicitly permits patient-specific secretome states to tighten the endothelial barrier while other GBM spheroid or inflammatory states degrade it. This dual-modality approach enables mechanistic interrogation of molecular signaling cascades alongside emergent multicellular behavior within the GBM perivascular niche. All simulations were parameterized using healthy baseline and GBM-state initial conditions derived from the literature and summarized in Table 1.

**Table 1:**
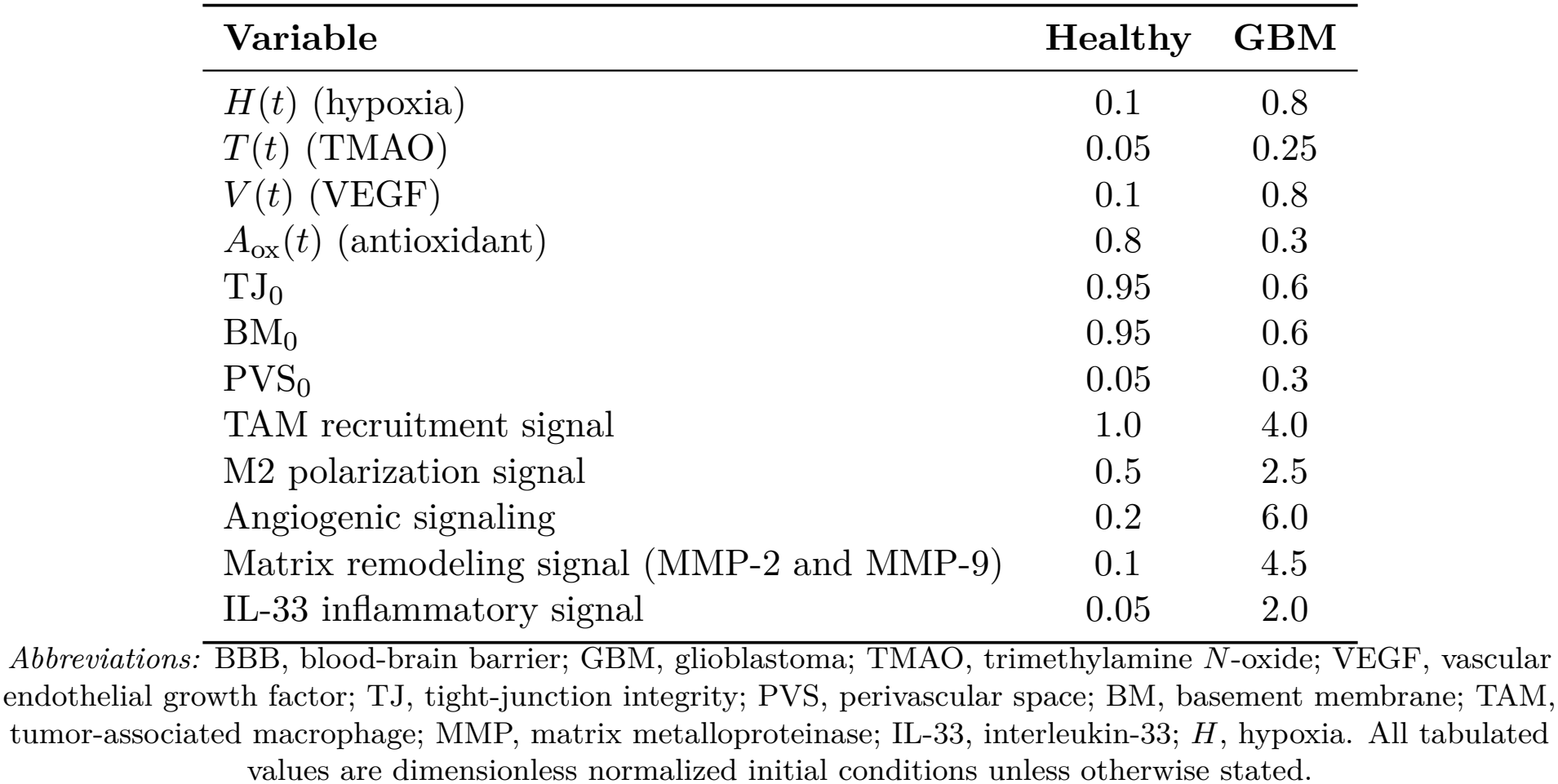
Baseline parameter values used for ODE simulations under healthy and GBM conditions. Unless otherwise stated, Table 1 variables are dimensionless normalized state variables or initial conditions rather than measured concentrations. Each entry is classified as an ODE state, initial condition with parameter provenance, or Morpheus-only structural variable are reported in Supplementary (Table S2, Table S3). Dynamical ODE states are hypoxia (H(t)), plasma TMAO exposure (T (t)), VEGF signaling (V (t)), mitochondrial antioxidant capacity (A_ox_(t)), tumor-associated macrophage recruitment (N_TAM_(t)), M2-like polarization (M_2L_(t)), angiogenic signaling (A_ang_(t)), matrix remodeling (MMP(t)) and IL-33 signaling (I_33_(t)). Tight-junction integrity (TJ_0_), basement-membrane integrity (BM_0_) and perivascular space expansion (PVS_0_) are Morpheus structural initial conditions, not dynamical ODE states. GBM values reflect pathological elevations or reductions relative to healthy baselines and were used to parameterize the coupled gut–liver–brain axis and BBB disruption models described below.

The general modeling philosophy follows a compartmental mass-balance approach. For any biological species *S* in a well-mixed compartment, the governing equation takes the form (Fan et al., 2023; Montgomery, 2025):

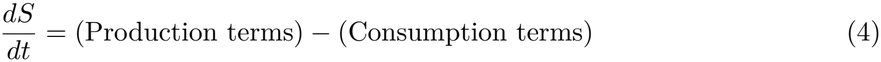

Each production and degradation term was derived from one of three mechanistic assumptions:

1. **Mass-action kinetics**, where reaction rates are proportional to the product of reactant concentrations (Fan et al., 2023; Montgomery, 2025). For a bimolecular reaction *A* + *B* → *P* with rate constant *k*, mass action kinetics define the reaction rate as:

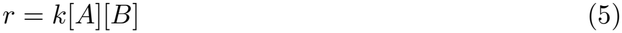

giving the ODE for species *A*:

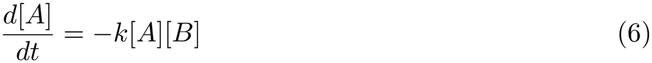
2. **Hill-function activation or repression**, where a sigmoidal response captures cooperative binding or transcriptional thresholds (Montgomery, 2025). These are the Hill functions for different scenarios, where *α* is the maximum production rate, *K* is the value of [*X*] at which the function equals 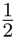, *n* is the Hill coefficient (degree of cooperativity; *n* = 1 is non-cooperative, *n >* 1 is cooperative), and *δ* is the degradation rate. Activating Hill function, models cooperative activation of a process by species *X*:

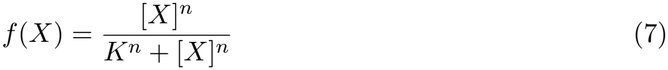

Repressing Hill function, models cooperative inhibition:

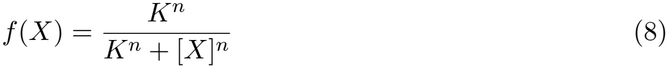

In an ODE for a species *P* whose synthesis is activated by *X*:

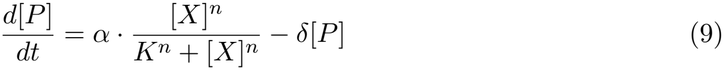
3. **Linear first-order kinetics**, where production or decay is proportional to a single species concentration. The selection among these forms for each term was guided by the underlying biochemical or biophysical mechanism, as described in each subsystem below (Singh et al., 2025).

For a species *S* that is produced at rate *α* and degrades proportionally to its own concentration:

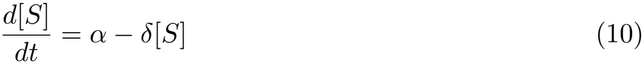

### 2.3 Mechanism for Gut–Liver Axis Derived TMAO Influx into Surrounding Astrocyte End Feet causing Edema and Consequent Injury

Experimental reports of TMAO transport across the BBB establish possible passage in specific models but do not establish pathophysiologically relevant parenchymal concentrations in human GBM; therefore, *T* (*t*) is treated as a normalized exposure drive. Once in the brain, TMAO activates NF-*κ*B and NLRP3 inflammatory pathways and drives ROS production in astrocytes. High TMAO levels stimulate expression of inflammatory mediators including NLRP3, IL-1*β*, IL-6, TNF-*α*, p-NF-*κ*B, and p-I*κ*B in astrocytes, induce oxidative stress, and promote astrocyte apoptosis, with these effects alleviated by NF-*κ*B signaling pathway inhibition as shown in mice (Janeiro et al., 2023). This ROS accumulation directly disrupts the polarized distribution of AQP4 water channels at astrocyte end-feet. Reactive oxygen species trigger the upregulation of aquaporin-4 (AQP4) in astrocytes and modulate its subcellular distribution via oxidative stress-induced caveolin-1 phosphorylation, contributing to edema formation; hydrogen peroxide was shown to induce a significant increase in AQP4 protein levels and increase AQP4 cell-surface expression in primary astrocyte cultures (Bi et al., 2017). Critically, this ROS-driven AQP4 upregulation is non-polarized: newly synthesized channels distribute uniformly across the astrocyte membrane rather than being targeted to end-feet, thereby uncoupling total AQP4 abundance from functional perivascular water clearance. In GBM peritumoral tissues, AQP4 expression is altered in perivascular astrocyte processes, the relative amount of perivascular AQP4 is more severely reduced starting from the peritumoral region, and the degree of AQP4 downregulation correlates with edema severity as assessed by MRI, while the degree of BBB alteration correlates with the edema index and AQP4 downregulation (Tacchio et al., 2019). The hypoxic GBM microenvironment further amplifies this oxidative burden through ROS-HIF-1*α* crosstalk. In glioblastoma, cycling hypoxia induces upregulation of NADPH oxidase subunit 4 (NOX4) and elevated ROS levels, concomitant with increased HIF-1 activation and tumor cell growth; knockdown of NOX4 inhibited these effects, establishing ROS as a critical mechanistic driver of hypoxia-induced GBM progression. This hypoxic oxidative environment drives aquaporin-1 (AQP1) upregulation in GBM cells through HIF-1*α*-dependent transcription, with AQP1 then mediating transcellular water export into the interstitium (Ji et al., 2022; Singh et al., 2025; Zhang et al., 2017). Hypoxia increases AQP1 mRNA and protein levels in the 9L glioma cell line, with transcriptional regulation confirmed through HIF-1*α*-dependent luciferase induction; incubation in hypoxia or treatment with hypoxia mimetics produced dose- and time-dependent induction of AQP1 promoter activity and stopped-flow experiments confirmed increased water permeability in hypoxic glioma cells (Singh et al., 2025).

#### 2.3.1 Derivation of the ROS Equation

ROS is produced in the mitochondrial electron transport chain when TMAO impairs antioxidant enzyme activity. The primary endogenous scavenger of superoxide radicals is superoxide dismutase (SOD). We therefore modeled ROS dynamics as a balance between TMAO-driven production and SOD-mediated clearance (Wang et al., 2025; Womeldorff et al., 2014).

##### Step 1: Production term

ROS is produced in the mitochondrial electron transport chain and is represented phenomenologically by a linear exposure-response term.

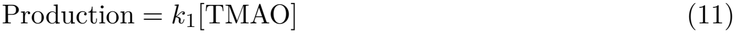

##### Step 2: Degradation term

In the present model, ROS clearance is approximated by the effective bilinear law yielding a second-order degradation term:

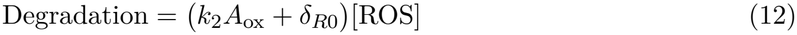

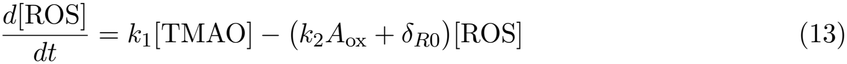

where *δ*_*R*0_ is antioxidant-independent basal clearance. Steady state [ROS]^∗^ = *k*_1_[TMAO]*/*(*k*_2_*A*_ox_ + *δ*_*R*0_) stays finite, and TMAO still raises ROS monotonically.

Elevated TMAO or reduced antioxidant capacity therefore raises ROS burden monotonically. In gliomas, SOD2 is often overexpressed, enabling tumor cells to evade ROS-induced apoptosis; however, targeting SOD to increase ROS levels in tumor cells enhances treatment effectiveness, and SOD2 expression is linked to tumor aggressiveness, making it a potential prognostic marker.

#### 2.3.2 Derivation of AQP4

Hydrogen-peroxide studies support oxidative modulation of AQP4 membrane abundance/localization, whereas TMAO studies support oxidative and inflammatory stress. The model links these observations as a hypothesis rather than as a directly demonstrated TMAO-to-AQP4 mechanism in GBM. ROS triggers upregulation of AQP4 in astrocytes, with hydrogen peroxide inducing a significant increase in AQP4 protein levels, an effect reversed by the antioxidant N-acetylcysteine, and increasing AQP4 cell-surface expression independently of its increased synthesis, through oxidative stress-induced caveolin-1 phosphorylation that modulates AQP4 subcellular distribution. Critically, this ROS-driven upregulation is non-polarized in GBM. In GBM, immunofluorescence data confirm a strong increase in AQP4 in parenchymal membranes that are normally weakly positive, while the relative amount of the perivascular anchoring isoform AQP4ex is more severely reduced starting from the peritumoral region, with AQP4ex downregulation correlating with edema severity. This uncoupling of total AQP4 abundance from perivascular localization means newly synthesized channels are distributed uniformly across the astrocyte membrane rather than targeted to end-feet, decoupling total AQP4 upregulation from functional glymphatic clearance.

##### Step 1: Production

Linear mass-action ROS-driven transcriptional and post-translational upregulation:

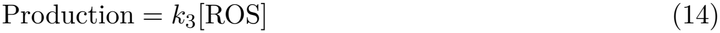

##### Step 2: Degradation

Constitutive first-order AQP4 protein turnover via lysosomal and proteasomal pathways:

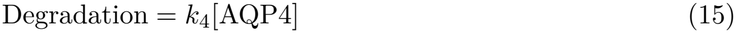

##### Step 3: Full equation

AQP4ex is treated as a contributor to and marker of perivascular AQP4 organization within the broader agrin-DAPC scaffold, rather than as the sole anchoring determinant.

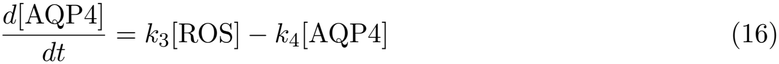

#### 2.3.3 Derivation of Perivascular AQP4 (AQP4_pv_)

Under healthy conditions, AQP4 is anchored ~10-fold more densely at astrocyte end feet than elsewhere, maintained by the DAPC (*α*-syntrophin, *α*-dystrobrevin, Dp71, dystroglycan) (Abreu-Rodríguez et al., 2011; Singh et al., 2025; Starruß et al., 2014). In GBM, this polarization is lost via two convergent mechanisms: (1) tumor-induced degradation of the ECM proteoglycan agrin, which is required for DAPC anchorage to the basal lamina – in human GBM, AQP4 redistribution across the entire glioma cell surface correlates directly with agrin loss (Bi et al., 2017; Valente et al., 2022); and (2) ROS-mediated oxidative disruption of DAPC scaffolding proteins (Dp71, *α*-syntrophin), collapsing the perivascular AQP4 pool (AQP4_*pv*_) and impairing glymphatic clearance (Hsieh et al., 2011; Nowacka et al., 2025).

##### Step 1: Loss term

ROS-mediated displacement of AQP4_*pv*_ from anchoring sites was modeled as a bimolecular mass-action process, where both ROS and the existing perivascular pool must be present for displacement to occur:

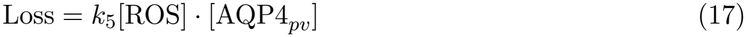

##### Step 2: Restoration term

In the absence of oxidative stress, a passive redistribution process – representing DAPC-mediated re-anchoring or trafficking of newly synthesized AQP4 to end-feet – was modeled as proportional to the deficit from a physiological baseline AQP4_0_:

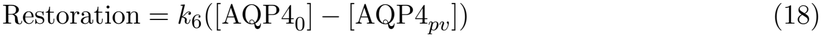

This term ensures that AQP4_*pv*_ decays toward zero under sustained high ROS, while recovering toward AQP4_0_ when ROS normalizes.

##### Step 3: Full equation

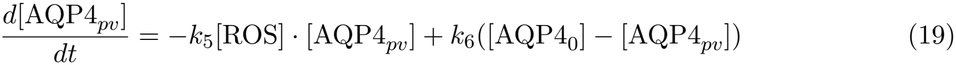

#### 2.3.4 Derivation of AQP1

AQP1 is expressed on GBM cells and mediates transcellular water export into the interstitium (Singh et al., 2025). AQP1 transcription is driven by HIF-1*α* via HIF-binding domains in the AQP1 proximal promoter, confirmed in glioma cell lines by hypoxia mimetics and HIF-1*α* siRNA knockdown. In GBM, constitutive Warburg-effect glycolysis produces abundant lactate (Wang et al., 2025), which stabilizes HIF-1*α* and sustains AQP1 upregulation; lactate thus serves as a model proxy for hypoxic drive rather than a direct transcriptional inducer (Katsushima et al., 2023).

##### Step 1: Production term

Lactate-driven AQP1 upregulation was modeled as first-order, with lactate serving as a proxy for the degree of hypoxia-driven metabolic reprogramming:

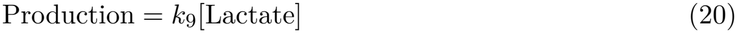

##### Step 2: Degradation term

First-order protein turnover:

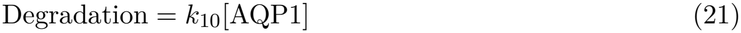

##### Step 3: Full equation

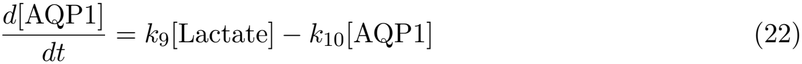

#### 2.3.5 Derivation of Edema

Astrocyte end-foot edema is modeled as the net result of two effective influx terms opposed by one effective clearance term. AQP1 alters membrane water permeability with the sign and magnitude of water flux being determined by the imposed hydraulic/osmotic driving force *H*_in_ and AQP1 expression (Abreu-Rodríguez et al., 2011). Perivascular AQP4 (AQP4_pv_) is modeled as a facilitator of perivascular water exchange and clearance; loss of AQP4 polarization in GBM therefore reduces effective clearance despite preserved or increased total AQP4 expression (Noell et al., 2012; Singh et al., 2025; Zhang et al., 2017).

##### Step 1: AQP1-driven influx

Water exported by AQP1 enters the end-foot at a rate proportional to AQP1 expression and the inward hydraulic driving force *H*_*in*_:

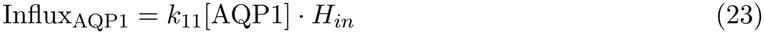

##### Step 2: AQP4-driven osmotic influx

Non-polarized AQP4 mediates net inward water flux driven by the oncotic pressure gradient ΔΠ:

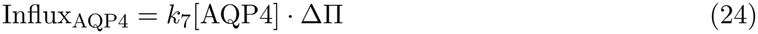

##### Step 3: AQP4_*pv*_-driven clearance

Polarized perivascular AQP4 enables glymphatic water efflux proportional to its functional abundance and a fractional clearance rate:

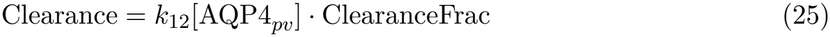

##### Step 4: Full equation

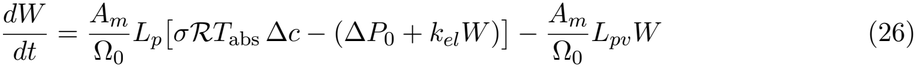

with 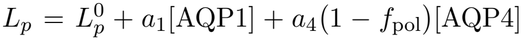and *L*_*pv*_ = *a*_*pv*_ *f*_pol_ [AQP4]. The steady state is bounded, and AQP1/AQP4 set a hydraulic permeability rather than driving directional flux.

Here *f*_pol_ ∈ [0, 1] is the fraction of total AQP4 that is perivascularly polarised, so that [AQP4_*pv*_] = *f*_pol_ [AQP4]; *f*_pol_ = 1 is fully end-foot polarised and *f*_pol_ = 0 fully mislocalised, which is the quantity that oxidative DAPC disruption reduces. The remaining symbols are: *A*_*m*_, membrane area; Ω_0_, reference volume; *L*_*p*_, hydraulic conductivity of the membrane; *σ*, reflection coefficient (solvent drag); *RT*_abs_, the product of the universal gas constant *R* and absolute temperature *T*_abs_ (osmotic pressure term; *T* (*t*) is reserved for the TMAO drive); Δ*c*, solute concentration difference across the membrane; Δ*P*_0_, initial hydrostatic pressure difference; *k*_*el*_, elastic stiffness of the membrane; *L*_*pv*_, permeability to solute/volume flow; *W*, water content (swelling) of the end-foot compartment.

##### Step 5: Astrocyte area coupling

Edema accumulation is coupled to astrocyte morphology in the Morpheus model through a dynamic target-area update. The lattice is two-dimensional and is assigned no slab thickness, so the Morpheus cell constraint is an area in *µ*m^2^ and no volume conversion is defined:

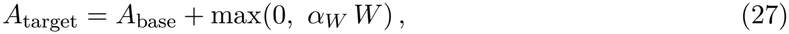

with *A*_base_ the baseline astrocyte target area and *α*_*W*_ chosen so that *α*_*W*_ *W* carries units of area (Supplementary Table S3).

### 2.4 circRNA–miRNA–Transcription-Factor Regulation of Endothelial Tight Junctions

#### 2.4.1 Conceptual Basis

Glioblastoma multiforme (GBM) progressively disrupts the blood–brain barrier (BBB), a selective endothelial interface maintained by tight junction proteins (TJPs), principally claudin-5, occludin, and ZO-1. In GBM tissue, these proteins are consistently downregulated at tumor-associated capillaries, correlating with increased paracellular permeability, peritumoral edema, and facilitated invasion (Womeldorff et al., 2014). A key mechanism underlying this disruption is the constitutive secretion of extracellular vesicles (EVs), nanoscale, lipid bilayer-enclosed particles carrying proteins, lipids, and RNA cargo. Critically, tumor-derived EVs are not confined to the local parenchyma; Morad et al. demonstrated in zebrafish and organ-on-chip models that they can breach the intact BBB via transcytosis, positioning GBM-derived EVs as active upstream initiators of barrier dysfunction rather than passive byproducts of a compromised vasculature (Singh et al., 2025). Once internalized by brain microvascular endothelial cells, EV cargo, particularly non-coding RNA, can fundamentally alter gene expression programs governing tight junction synthesis (Wang et al., 2025). Within endothelial recipient cells, GBM-derived circRNAs function predominantly as competitive endogenous RNAs (ceRNAs), sequestering miRNAs away from downstream mRNA targets through multiple miRNA response elements (Singh et al., 2025; Zhang et al., 2017). The functional consequences for BBB integrity have been demonstrated in several experimental systems. Circ-USP1, the circular RNA of ubiquitin-specific protease 1 (USP1), disrupts barrier integrity on knockdown, increasing permeability and decreasing claudin-5, occludin, and ZO-1; the effect is mediated through miR-194 − 5*p* and FLI1 (Gao et al., 2020). Similarly, circRNA_001160 sponges miR-195-5p to modulate ETV1-driven tight junction transcription, while circLphn3 acts as a miR-185-5p sponge to protect ZO-1 expression (Cheng et al., 2021; Li et al., 2019; Liu et al., 2025). Complementing this, miR-429 directly targets and downregulates ZO-1 and occludin in glioma endothelial cells, while lncRNA TUG1 sequesters miR-144 to protect HSF2-driven transcription of all three canonical TJPs (Singh et al., 2025; Tacchio et al., 2019). In the Li and Gao axes, free miR-195-5p and miR-194-5p repress ETV1 and FLI1, respectively; therefore circRNA sponging relieves repression and increases TJP-supporting transcription (Wang et al., 2025). The mathematical modeling in Steps 1–6 below captures the dynamics of this cascade: from EV-mediated circRNA delivery, through competitive miRNA sequestration, to TJP regulation modeled by a cooperative Hill activation function.

##### Step 1 – EV Secretion and Diffusion

GBM cells are hyper-secretors of EVs, releasing approximately 10,000 EVs per cell over 48 hours in a spatially and temporally non-uniform manner governed by local hypoxia, metabolic state, and vessel proximity (Katsushima et al., 2023). EV secretion in vivo is heterogeneous, with distinct tumor cell subpopulations releasing different EV subtypes at variable rates and with variably packaged RNA cargo (Morad et al., 2019). The present model does not resolve that heterogeneity at the level of the secreting cell: EV-borne circRNA enters the endothelial compartment at a constant rate *s*_*E*_ and is removed by uptake and first-order decay,

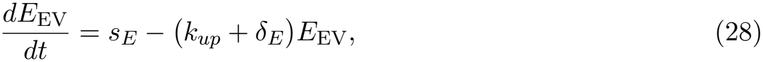

where *s*_*E*_ is the constant EV source rate, *k*_*up*_ the endothelial uptake rate and *δ*_*E*_ the decay rate (Table S2). Stochastic EV release is not represented. The only cell-to-cell variability in the model is the astrocyte parameter draw described in Section 2.8.

##### Step 2 – CircRNA Dynamics with Sponge Complex

EV uptake by endothelial cells is an active, dose-dependent process in which intracellular EV content increases linearly with extracellular concentration, justifying the first-order uptake term EV input or uptake (EV) *k*_*up*_[*EV*] (Brunt et al., 2020; Zhang et al., 2017). The covalently closed structure of circRNAs confers exonuclease resistance and an intracellular half-life exceeding 48 hours, making their degradation well-approximated by the low first-order rate constant *δ*_*C*_ (Liu et al., 2025). The reversible sponge complex terms follow directly from mass-action kinetics applied to the bimolecular binding reaction intercellular circRNA (C) and free cognate miRNA (miR) to circRNA-miRNA complex (X) is *C* + *miR* ⇌ *X*, the standard formulation for ceRNA–miRNA complex formation (Figliuzzi et al., 2013).

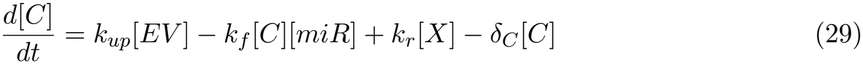

Mature miRNA in endothelial cells is produced constitutively at background rate *α*_*miR*_ and degrades with first-order kinetics, independent of the ceRNA network (Tacchio et al., 2019). The mass-action binding and release terms are shared symmetrically with the circRNA equation, reducing the pool of free, silencing-competent miRNA (Singh et al., 2025). For reversible binding alone, the conserved moieties are *C*_tot_ = *C* + *X* and *M*_tot_ = *M* + *X*; complex degradation or recycling changes these balances according to the specified processing pathway (Wang et al., 2025).

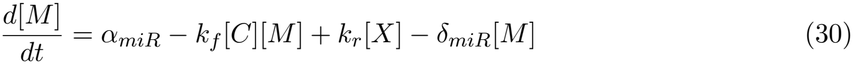

The sponge complex *X* forms via bimolecular circRNA–miRNA binding and is lost through reverse dissociation and first-order degradation, following the canonical mass-action representation for reversible complex formation (Katsushima et al., 2023). We therefore treat *δ*_*X*_[*X*] as a phenomenological complex-loss term. If catalytic recycling is modeled explicitly, recycled miRNA is returned to the *M* equation, whereas stoichiometric loss removes both RNA moieties (Morad et al., 2019; Singh et al., 2025).

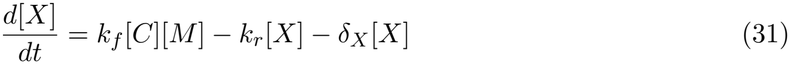

For the reaction *C* + *M* ⇌ *X* the conserved moieties are *C* + *X* and *M* + *X*:

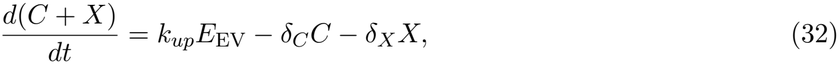

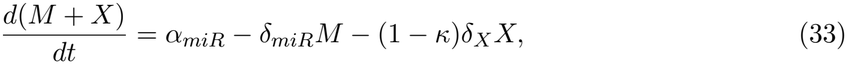

where *κ* ∈ [0, 1] is the fraction of miRNA recycled intact on complex turnover.

##### Step 3 – circRNA_001160 sponges miR-195-5p to modulate ETV1-driven tight junction transcription

For circRNA_001160, the experimentally supported regulatory chain is

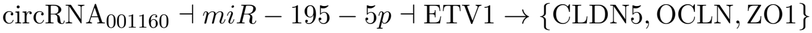

The circRNA-miRNA-TF subsystem is therefore interpreted as an endothelial barrier-stabilizing arm that can delay, but not necessarily prevent, transitioning to a high-damage state when VEGF/MMP/ROS forces dominates.

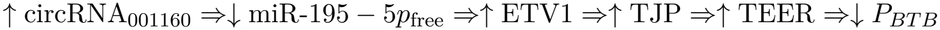

Li et al. reported that knockdown of circRNA_001160 increases BTB permeability, whereas ETV1 promotes transcription of ZO-1, occludin, and claudin-5 (Li et al., 2019). Because miR-195 − 5*p* represses ETV1 (F), the transcription-factor equation should contain a *repressive* Hill dependence on free miRNA:

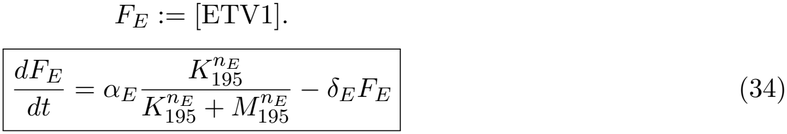

where *M*_195_ denotes free miR-195 − 5*p*. Consequently,

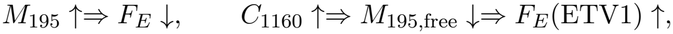

##### Step 4 – circ-USP1 knockdown disrupts barrier integrity mediated through miR-194 − 5*p* and FLI1

The circ-USP1 pathway is

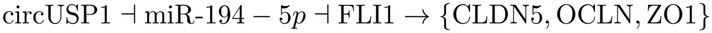

For the circ-USP1 branch, define *F*_*F*_ := [FLI1] and use

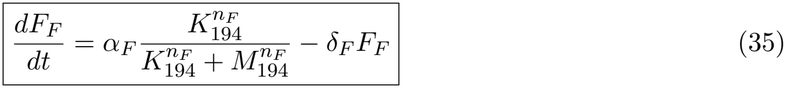

with *M*_194_ denoting free miR-194 − 5*p*.

##### Step 5 – Supported circRNA axes are retained, tight-junction production can be driven by both ETV1 and FLI1

For the primary simulation, we use the *circRNA*_001160_*/miR* − 195 − 5*p/ETV*1 branch; the *circ* − *USP*1*/miR* − 194 − 5*p/FLI*1 axis is retained as an experimentally supported alternative or sensitivity branch:

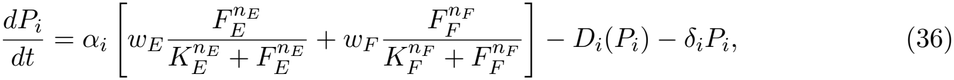

where *P*_*i*_ ∈ {*C*5, *OCLN, ZO*1}, *w*_*E*_, *w*_*F*_ ≥ 0, *w*_*E*_ + *w*_*F*_ = 1, and *D*_*i*_ collects protein-specific VEGF/MMP/ROS degradation or internalization terms. This formulation is preferable for publication because each regulatory sign can be mapped to a specific experimentally characterized molecular axis.

##### Step 6 – Tight Junction Protein Dynamics with Hill Activation

In the implemented TJP equations, ETV1 provides the cooperative positive drive to CLDN5, OCLN, and ZO-1 production where free miR-195-5p acts upstream as a repressor of ETV1. The protein pool is resolved into its three canonical components, claudin-5 (*C*5), occludin (*OCLN*), and ZO-1 (*ZO*1), so that the composite integrity *TJ* (*t*) = *w*_*C*_*C*5+*w*_*O*_*OCLN* +*w*_*Z*_*ZO*1 introduced in Eq. (1) is driven by explicit protein dynamics. Φ_RAGE_(*t*) denotes the RAGE-dependent CLDN5 production flux and therefore has the same units as *dC*5*/dt*. We reserve *R*(*t*) for ROS and write the receptor state explicitly as RAGE(*t*). Claudin-5 alone receives the RAGE-dependent tightening production Φ_RAGE_ (Eq. 41) and is the most sensitive to matrix-metalloproteinase proteolysis; occludin alone carries VEGF-dependent phosphorylation/internalization; ZO-1 is regulated by miRNA and MMP only. The protein-specific weights satisfy *w*_*C*_ + *w*_*O*_ + *w*_*Z*_ = 1 with *w*_*C*_ *> w*_*O*_ ≈ *w*_*Z*_, reflecting the dominance of claudin-5 in transendothelial electrical resistance (Mathew-Schmitt et al., 2024; Sica et al., 2025). For a single circRNA_001160/ETV1 branch:

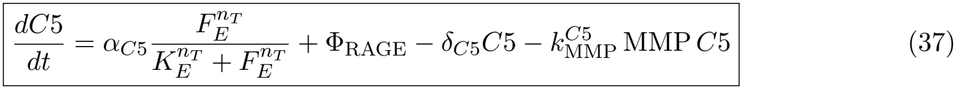

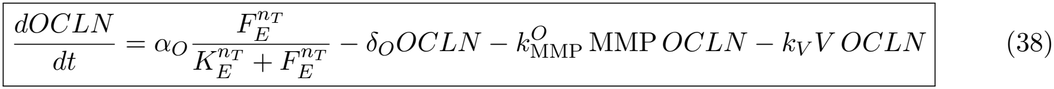

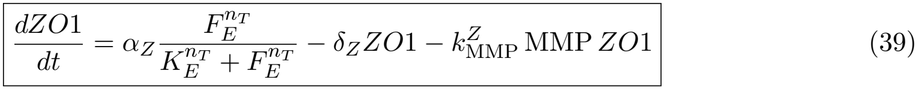

The causal sign is now

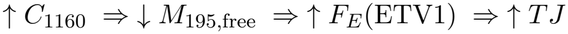

The advanced-glycation-end-product receptor *RAGE*(*t*) that drives the Sica tightening branch is governed by its own first-order balance, produced in proportion to a patient-specific GSC-secretome drive *s*_*R*_ and cleared with rate *δ*_*R*_:

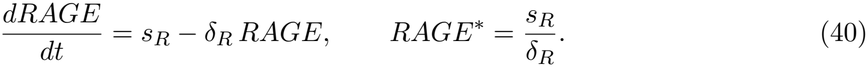

The corresponding claudin-5 tightening production, used both in the benchmarking branch above and in the resolved claudin-5 equation of the tight-junction model is

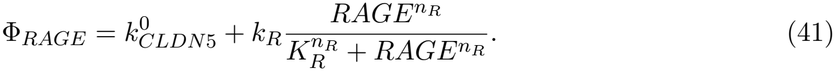

Raising the secretome drive *s*_*R*_ elevates *RAGE*^∗^ and hence Φ_RAGE_, tightening the barrier through *C*_5_; this renders the Sica RAGE–pERK/ERK regime a controllable counter-branch to the disruptive VEGF/EV/MMP forcing rather than an isolated expression (Sica et al., 2025).

### 2.5 Immune-Driven Angiogenic Remodeling

Among the defining hallmarks of glioblastoma (GBM) is its capacity to construct a self-reinforcing immunosuppressive and pro-angiogenic tumor microenvironment (TME) that simultaneously neutralizes anti-tumor immunity and actively dismantles the structural integrity of the blood–brain barrier (BBB) (Anwar et al., 2025; König et al., 2024). GBM cells secrete a coordinated array of chemokines and cytokines that convert what would ordinarily be a hostile inflammatory response into cellular programs that instead accelerate tumor expansion, vascular remodeling, and invasion (Noell et al., 2012; Simon et al., 2022). At the cellular level, the TME is organized into spatially distinct layers: a hypoxic/necrotic core dominated by mesenchymal-hypoxic tumor cells, a hypoxia-associated layer harboring inflammatory macrophages, and a perivascular angiogenic hub populated by conventional macrophages and endothelial cells, each possessing a functionally and molecularly distinct immune composition that amplifies tumor progression (Miranda-Goncalves et al., 2016; Saadoun et al., 2002). A central axis in this immunosuppressive architecture is the CCL2/CCR2 signaling axis, through which GBM-secreted CCL2 and CSF1 mobilize Ly6C^+^CCR2^+^ inflammatory monocytes from bone marrow, directing their transendothelial migration to sites of tumor-driven inflammation (Duan et al., 2018; Iliff et al., 2012). CCL2 is further essential for recruiting regulatory T cells (Tregs) and myeloid-derived suppressor cells (MDSCs), collectively establishing a widespread immunosuppressive network (Figliuzzi et al., 2013). Complementary chemokine axes, CX3CL1/CX3CR1 for microglial chemotaxis and CXCL12/CXCR4 upregulated under hypoxia, promote aberrant angiogenesis and sustain the immunosuppressive phenotype of tumor-associated macrophages (TAMs) via HIF-1*α* (Barbagallo et al., 2021; Olivier et al., 2020). Once established, bone marrow-derived macrophages (BMDMs) and brain-resident microglia collectively constitute the TAM population, accounting for 30–50% of the total tumor cell mass in human GBM (Hambardzumyan et al., 2016; Zhao et al., 2025). These developmentally distinct populations occupy complementary spatial niches: microglia localize predominantly to the tumor-brain interface, driving invasion through MMP-mediated ECM remodeling, while BMDMs aggregate in perivascular and necrotic regions promoting immunosuppression and aberrant neovascularization (Ginhoux et al., 2010; Li and Barres, 2018). TAMs can comprise a substantial fraction of the tumor-associated cellular compartment in GBM; the reported percentage depends on the denominator and method of quantification and is therefore stated with that denominator explicitly (Banerjee et al., 2023; Wang et al., 2022; Yin et al., 2022). Three principal programs converge to form an interlocked, self-amplifying remodeling cascade: M2 TAM-driven VEGF/ANG2/MIF angiogenesis, MMP-mediated ECM proteolysis and BBB degradation, and IL-33-mediated endothelial activation and immune recruitment (Anwar et al., 2025; Causemann et al., 2026; König et al., 2024; Mathiisen et al., 2010). This cascade is further reinforced by EV-mediated miRNA transfer that epigenetically reprograms microglial gene expression, by lactate-driven HIF-1*α* activation that suppresses T cell function, and by spatially organized TAM subpopulations producing region-specific angiogenic signals (Abikenari et al., 2025; Liu et al., 2012; Saadoun et al., 2002; Sweeney et al., 2016). Understanding this cascade in its full mechanistic complexity, incorporating TAM heterogeneity, dual cellular origins, epigenetic reprogramming, and exosome-mediated intercellular communication, is essential for designing therapeutic strategies capable of dismantling, rather than merely perturbing, the immunosuppressive and pro-angiogenic TME of GBM (Castro Dias et al., 2019; Hambardzumyan et al., 2016; Jiang et al., 2022).

#### 2.5.1 Derivation Steps

Every activating edge in this module uses the same bounded response

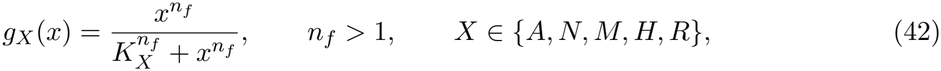

which bounds the positive feedback and is what permits two coexisting barrier states rather than unbounded growth.

##### Step 1 – GBM Signaling Source

GBM cells sustain continuous, high-level secretion of protumorigenic molecules – including VEGF, PDGF, EGF, and SDF-1 – independent of acute stimuli, as confirmed by conditioned media analysis and transcriptomic profiling of brain tumor-initiating cells. The linear clearance term applies standard first-order decay, widely employed in ODE-based tumor-signaling models to capture intrinsic molecular loss in the absence of additional interactions (Qian et al., 2020).

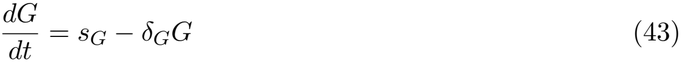

##### Step 2 – TAM Recruitment

Recruitment is driven by two saturating cues — the angiogenic signal *A*_ang_ and oxidative priming *R* — acting on a finite recruitable pool, with first-order turnover of the resident population. A logistic factor bounds the recruitable pool at *N*_max_, so that *N*_TAM_ saturates rather than growing without bound under sustained drive, and the *k*_*R,N*_ term is the point at which systemic TMAO enters the immune arm. Because recruitment is where the immune arm couples to the closed loop, the balance for *N*_TAM_ is stated once, in closed form, as Eq. (48) of Section 2.6.

##### Step 3 – M2 Polarization

M2 polarization in GBM is driven by two parallel inputs: anti-inflammatory cytokines such as IL-4 and IL-10 acting on the TAM pool, and tumor-derived TGF-*β* and IL-10 acting directly on macrophages via Smad3 signaling. This dual-input additive structure has formal ODE precedent, with deterministic models demonstrating that TGF-*β*, IL-10, and IL-4 cooperatively drive M2 skewing through positive feedback loops capable of producing bistable switch-like dynamics (Li et al., 2021). Cytokine-driven polarization is represented by *C*_*cyt*_(*t*), the aggregate anti-inflammatory cytokine drive (IL-4, IL-10, TGF-*β*) acting on the TAM pool:

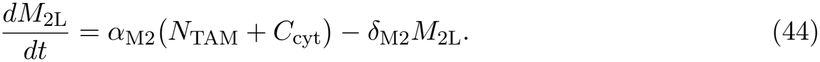

##### Step 4 – Angiogenic Signaling

Both GBM cells and M2-like TAMs contribute to the pro-angiogenic milieu, and hypoxia adds an endogenous component through HIF-1*α*-driven VEGF transcription. The angiogenic signal is therefore written as the balance of an exogenous drive *β*, a saturating hypoxia-dependent source, and first-order clearance; that balance is stated once as Eq. (47) of Section 2.6. Here *β* is the exogenous angiogenic/VEGF drive used as the continuation parameter in Section 3.5 and Figure 5, *k*_*AH*_ is the hypoxia-to-angiogenic gain, and *δ*_*A*_ is the clearance rate. Setting *β* = 0 leaves only the hypoxia-driven component, so the phase-diagram abscissa has an unambiguous meaning: the angiogenic burden imposed on the vessel segment independently of its own hypoxic state.

##### Step 5 — Endothelial Activation

VEGF activates quiescent endothelial tip cells, initiating migration through the extracellular matrix and capillary sprout formation. Angiopoietin-2 amplifies this response by promoting basal lamina remodeling, endothelial proliferation, and new vessel sprouting, acting as a context-dependent modifier that is pro-angiogenic in the presence of VEGF — a mechanism central to the characteristic hypervascularity of GBM (Tacchio et al., 2019). Endothelial activation is therefore written as first-order induction by the angiogenic signal with first-order return to quiescence:

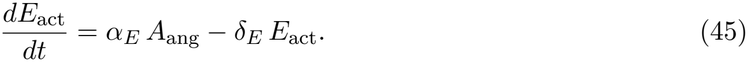

##### Step 6 — Matrix Remodeling

M2-like TAMs are a major source of MMP-2 and MMP-9 in the GBM microenvironment, and hypoxia sustains protease expression in addition to the macrophage-derived contribution. Production is therefore written with two additive saturating sources and first-order inactivation; that balance is stated once, in closed form, as Eq. (49) of Section 2.6. Its first term scales protease output with the polarized macrophage fraction *M*_2*L*_ while saturating in total TAM abundance; the second is the hypoxia-dependent source, and *k*_*PH*_ *g*_*H*_(*H*) is the edge that closes the feedback loop.

##### Step 7 – IL-33 Inflammatory Signaling

Brain endothelial cells are a principal source of IL-33, where it localizes to chromatin and functions as a transcription factor, establishing the endothelial-proportional production term. IL-33/ST2 signaling drives microglial and endothelial activation, leukocyte recruitment, and – in GBM – orchestrates a pro-tumorigenic immune microenvironment characterized by elevated TAMs, monocytes, and microglia in both human specimens and murine models (Huang et al., 2021).

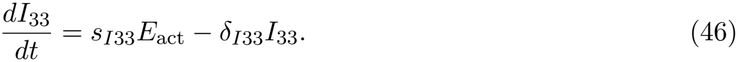

### 2.6 Feedback Closure and Bistability

The subsystems above are closed into a single loop so that barrier failure behaves as a state transition rather than a graded leak. Matrix degradation deepens local hypoxia; hypoxia raises angiogenic drive; angiogenic drive, with oxidative priming, recruits tumor-associated macrophages; and those macrophages, with hypoxia, sustain MMP-2/9 production, closing MMP → *H* → *A*_ang_ →*N*_TAM_ → MMP. Every activating edge uses the bounded response of Eq. (42). With *V* (*t*) ≡ *A*_ang_(*t*) and *β* the exogenous angiogenic source term, the closure is

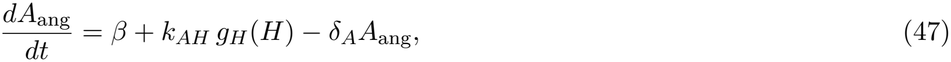

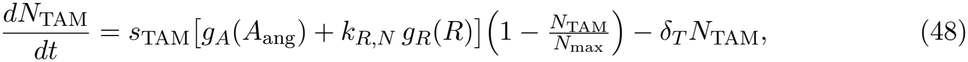

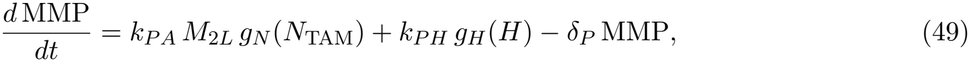

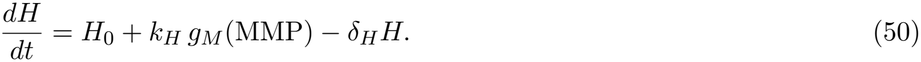

Systemic TMAO enters this loop only through oxidative priming: the *k*_*R,N*_ term in Eq. (48), and an oxidative enhancement of endothelial vesicle uptake in Eq. (29), *k*_up_ → *k*_up_ [1 + *k*_*R,E*_ *g*_*R*_(*R*)], so that *T* → *R* reaches both the immune and circRNA arms.

Over a range of *β* the closed system admits two locally stable states, an intact high-*TJ* state and a degraded low-*TJ* state, separated by a saddle; increasing *T* moves the saddle-node at which the intact state is lost toward lower *β*, and above a threshold exposure the intact state ceases to exist within the modelled parameter space. The damaged branch persists over a range of *β* below the forward fold, which we report as hysteretic persistence within the model rather than as biological irreversibility. For the reverse fold to occur at *β >* 0, so that recovery is a model prediction rather than a structural consequence of Eqs. (49)–(50), the MMP ↔ *H* loop gain on the upper branch must satisfy

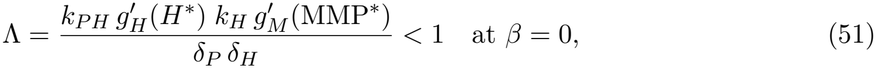

In the parameterization reported here the reverse fold lies at *β* ≈ 0, which corresponds to Λ ≥ 1: recovery is therefore outside the range of the present parameter set rather than a prediction of the model, and Λ should be evaluated for any parameter set in which non-structural recovery is claimed.

### 2.7 Parameterization and Initial Conditions

Parameters were initialized under two simulation states, healthy and GBM, using values drawn from published literature and calibrated to produce qualitatively consistent dynamics with known GBM pathophysiology (Table 1). The GBM state was characterized by significantly elevated hypoxia (*H*: 0.1 → 0.8), TMAO (0.05 → 0.25), VEGF (0.1 → 0.8), and angiogenic signaling (0.2 → 6.0), alongside reduced antioxidant capacity (0.8 → 0.3) and tight junction integrity (TJ_0_: 0.95 → 0.6).

Rate constants *k*_1_–*k*_12_ and stoichiometric coefficients were tuned so that healthy-state steady-state solutions corresponded to physiological values and GBM-state trajectories reproduced known pathological end-points including edema accumulation, TJP depletion, and sustained angiogenic signaling.

### 2.8 Spatial Simulation in Morpheus

Complementary to the ODE system, a two-dimensional multicellular simulation was built in Morpheus (Starruß et al., 2014) to represent the GBM perivascular niche (Supplementary Table S3). Cell populations– neurons, astrocytes with end-foot processes, pericytes, endothelial cells, and GBM cells at multiple invasion stages – were represented as discrete agents on a cellular Potts lattice embedded in continuous reaction–diffusion fields. Bone marrow-derived macrophages (BMDMs), comprising an estimated 30–50% of the GBM tumor mass, were represented as recruited monocyte-derived infiltrating agents.

The lattice was 500 × 500 nodes at 1 *µ*m per node, a 500 *µ*m square domain with periodic boundaries and a second-order neighbourhood, integrated for 6667 Monte Carlo steps at 3.33 MCS h^−1^, corresponding to 2000 h of simulated time. Molecular fields (O_2_, VEGF, TMAO, EV/circRNA and MMP) were implemented as diffusing and reacting extracellular substrates governing agent behaviour, migration and morphological remodelling; diffusion coefficients and source terms are given in Table S2. Field equations were advanced by an explicit Euler scheme and the per-cell ODE systems by fourth-order Runge–Kutta with a fixed step of Δ*t* = 0.1.

Coupling is two-way for endothelial cells and one-way for astrocytes: each endothelial agent reads the mean EV field beneath it, and the resulting tight-junction state alters chemotactic motility, which changes the field that agent subsequently samples; astrocytes read field values but do not feed back into them. Astrocyte parameters were either uniform across the population or drawn independently per cell from uniform intervals centred on the same values (heterogeneous condition, Table S2); this per-cell draw is the only source of variability in the model, which is otherwise deterministic and is run without a random seed.

Two limits of the spatial model should be stated explicitly. First, the endothelial compartment in the spatial runs is driven by prescribed VEGF and MMP ramps rather than by the closed loop of Section 2.6; the bifurcation results of Section 3.5 come from the ODE system, not from the Morpheus model, and the two are run separately. Second, the spatial simulations are illustrative: each condition is run once, without replicates, and no morphometric quantities are extracted from the resulting images. Healthy and GBM capillary microenvironments were simulated to visualize progressive structural disruption of the perivascular space, formation of irregular and leaky capillaries, and astrocyte end-foot displacement by invading tumor cells. All quantitative results reported below come from the ODE analysis of Sections 2.6 and 3.5.

## 3 Results

### 3.1 Baseline Healthy Microenvironment Architecture

Prior to introducing pathological perturbations, the baseline Morpheus spatial model (Fig. 1) establishes the architecture of a healthy prefrontal cortex white matter capillary and its surrounding microenvironment. In this configuration, neurons (orange) form a densely packed parenchymal field, astrocyte end feet (blue) form a continuous, near-complete perivascular sheath ensheathing the vessel wall, consistent with electron microscopic and computational reconstructions showing that astrocyte end feet enwrap nearly the entire cerebral microvasculature and define the perivascular spaces critical for fluid and solute exchange (Abreu-Rodríguez et al., 2011; Castañeyra-Ruiz et al., 2025). Pericytes (green) occupy their characteristic abluminal position, embedded within the basement membrane between the endothelium and astrocyte end feet, separated from each by distinct basal lamina layers (Abikenari et al., 2025; Sweeney et al., 2016). Endothelial cells (red) form a closed, contiguous ring constituting the vessel lumen, sealed by tight junction complexes composed of claudin-5, occludin, and ZO-1, which confer the BBB’s characteristic low permeability and high transendothelial electrical resistance (Castro Dias et al., 2019; Liu et al., 2012). This intact spatial arrangement, uninterrupted endothelial continuity, complete end-feet coverage, and normal pericyte contact, reflects the structural basis of BBB integrity and serves as the reference state against which subsequent GBM-driven perturbations (AQP4 mislocalization, end-feet retraction, tight junction loss, and tumor cell infiltration, denoted in pink in later figures) are compared.

**Figure 1:**
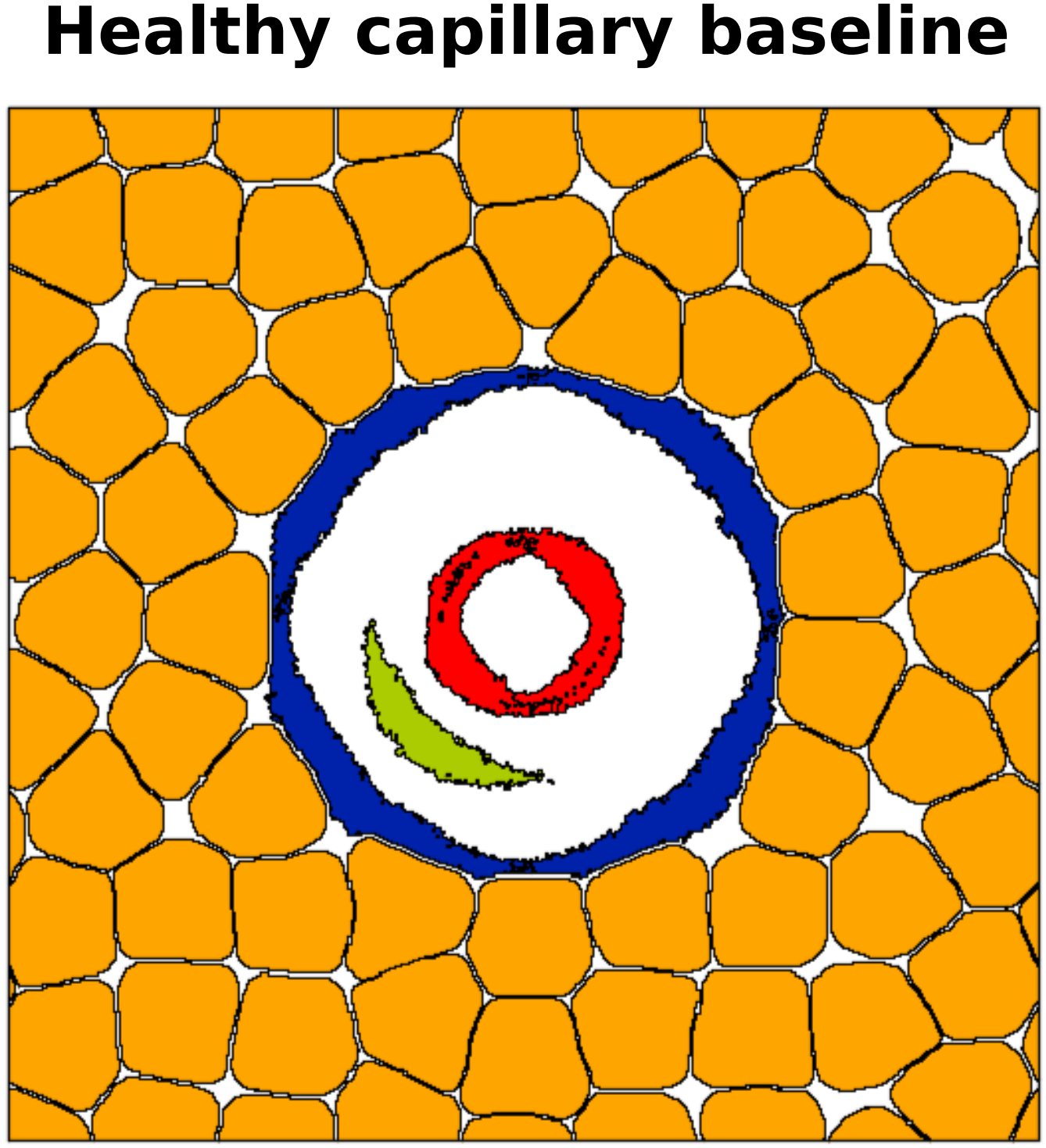
Healthy prefrontal cortex white matter capillary and surrounding microenvironment, used as the baseline state for all subsequent Morpheus spatial simulations. Neurons (orange) form a densely packed parenchymal field surrounding the capillary. Astrocyte end feet (blue) form a continuous, intact perivascular sheath ensheathing the vessel wall, maintaining a closed perivascular space. The pericyte (green) occupies its characteristic abluminal position adjacent to the endothelium, and endothelial cells (red) form a closed, contiguous ring constituting the vessel lumen. No GBM cells (pink) are present in this baseline configuration.

### 3.2 Gut–Liver Axis Derived TMAO Influx into Surrounding Astrocyte End Feet causing Edema and Consequent Injury

Coupled ODE simulations of the gut–liver–brain axis demonstrated that elevated plasma TMAO impairs mitochondrial antioxidant defenses, reducing modeled antioxidant capacity from a healthy baseline of 0.8 to 0.3 in GBM conditions (Fig. 2). This reduction mirrors findings in mammalian models showing that TMAO exposure produces neuronal senescence, mitochondrial abnormalities, and elevated ROS production (Jackson et al., 2025; Thakur et al., 2022). The antioxidant depletion observed in GBM simulations is similarly reflected in experimental work demonstrating that NRF2/KEAP1-mediated defenses are compromised in GBM cells alongside disrupted glycolysis, TCA cycle activity, and fatty acid metabolism (Maybee et al., 2022; Raychaudhuri et al., 2011).

**Figure 2:**
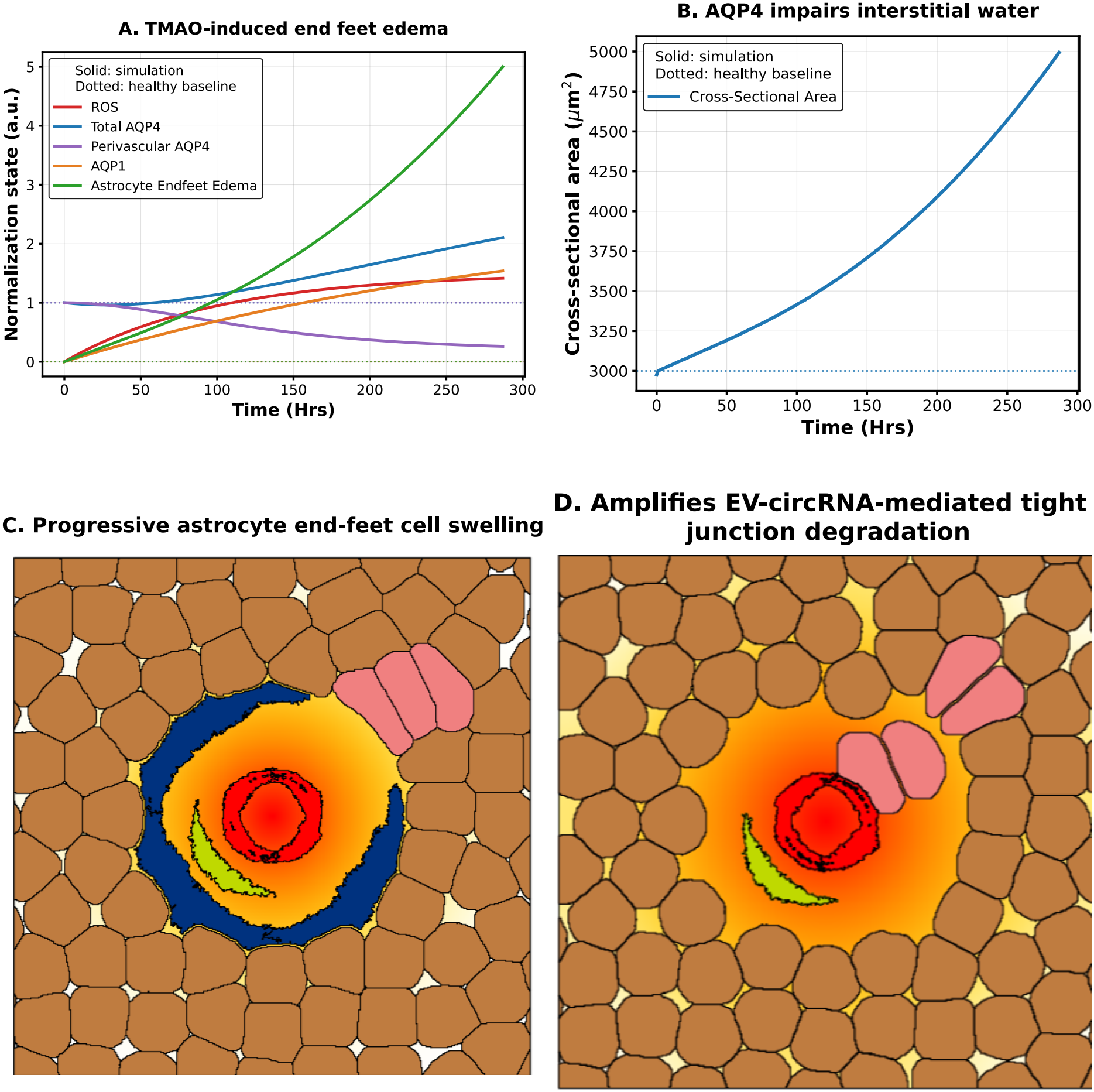
Modeled effects of TMAO-driven oxidative stress and AQP dysregulation on astrocyte end-feet edema in GBM. All molecular and edema trajectories in Figure 2 are shown as normalized model states (a.u.) unless a physical concentration has been independently calibrated. (A) ODE-simulated time courses showing core changes underlying TMAO-induced end feet edema: elevated TMAO impairs mitochondrial antioxidant capacity, increasing ROS accumulation, while AQP4 expression is upregulated overall but progressively lost from the perivascular pole (AQP4_pv_), disrupting polarized water efflux. (B) Loss of perivascular AQP4 impairs interstitial water clearance while AQP1 upregulation drives water export into the interstitium, .producing a simulated rise in astrocyte cross-sectional area over time. (C) Morpheus spatial simulation of end-feet edema: progressive astrocyte end-feet (blue) swelling compresses the perivascular space, with end feet expanding around the endothelium (red) and pericyte (green) as fluid accumulates. (D) Continued GBM cell (pink) invasion into the perivascular niche amplifies EV–circRNA-mediated tight junction degradation, compounding end feet swelling and barrier compromise.

The model’s prediction of selective perivascular AQP4 loss aligns with immunofluorescence data from human GBM tissue showing that AQP4ex, the isoform responsible for anchoring AQP4 at end feet, is almost entirely absent in tumoral regions, while canonical isoforms appear delocalized (Castañeyra-Ruiz et al., 2025; Valente et al., 2022). Physical displacement of astrocyte end-feet in the model is consistent with xenotransplantation studies in which perivascular invasion by GBM cells was confirmed by AQP4 and CD31 co-staining, with end feet observed in regions of high vessel association.

The simulated increase in interstitial water export via AQP1 upregulation corresponds to experimental findings that AQP1 overexpression in C6 rat glioma cells increased cell viability by 23% and mean migration distance by 67%, with downstream transcriptional effects on FOXO4, MAZ, and E2F identified (Guan et al., 2023). The resulting end feet swelling and edema accumulation seen in the model and corroborated by Morpheus spatial simulations are consistent with the combined AQP1 and AQP4 dysregulation documented across these experimental systems.

### 3.3 Tight Junction Degradation in Endothelial Cells Due to Influx of Extracellular Vesicles Containing Pathogenic circRNA in GBM

ODE modeling captured the sequential rise in free circRNA and corresponding suppression of tight junction proteins in GBM endothelial cells (Fig. 3). The modeled increase in circRNA burden reflects experimental evidence that GBM-derived exosomes carry circRNAs that sponge miRNAs to disinhibit oncogenic targets, and that this mechanism transfers TMZ resistance from resistant to sensitive GBM cells (Dubinski et al., 2016; Lindau et al., 2013). The specific role of circRNA–miRNA axes at the BBB is supported by work showing that circRNA_001160, induced by polypyrimidine tract-binding protein 1 (PTBP1), sponges miR-195-5p to upregulate ETV1, which drives tight junction protein expression in glioma endothelial cells (Jackson et al., 2025).

**Figure 3:**
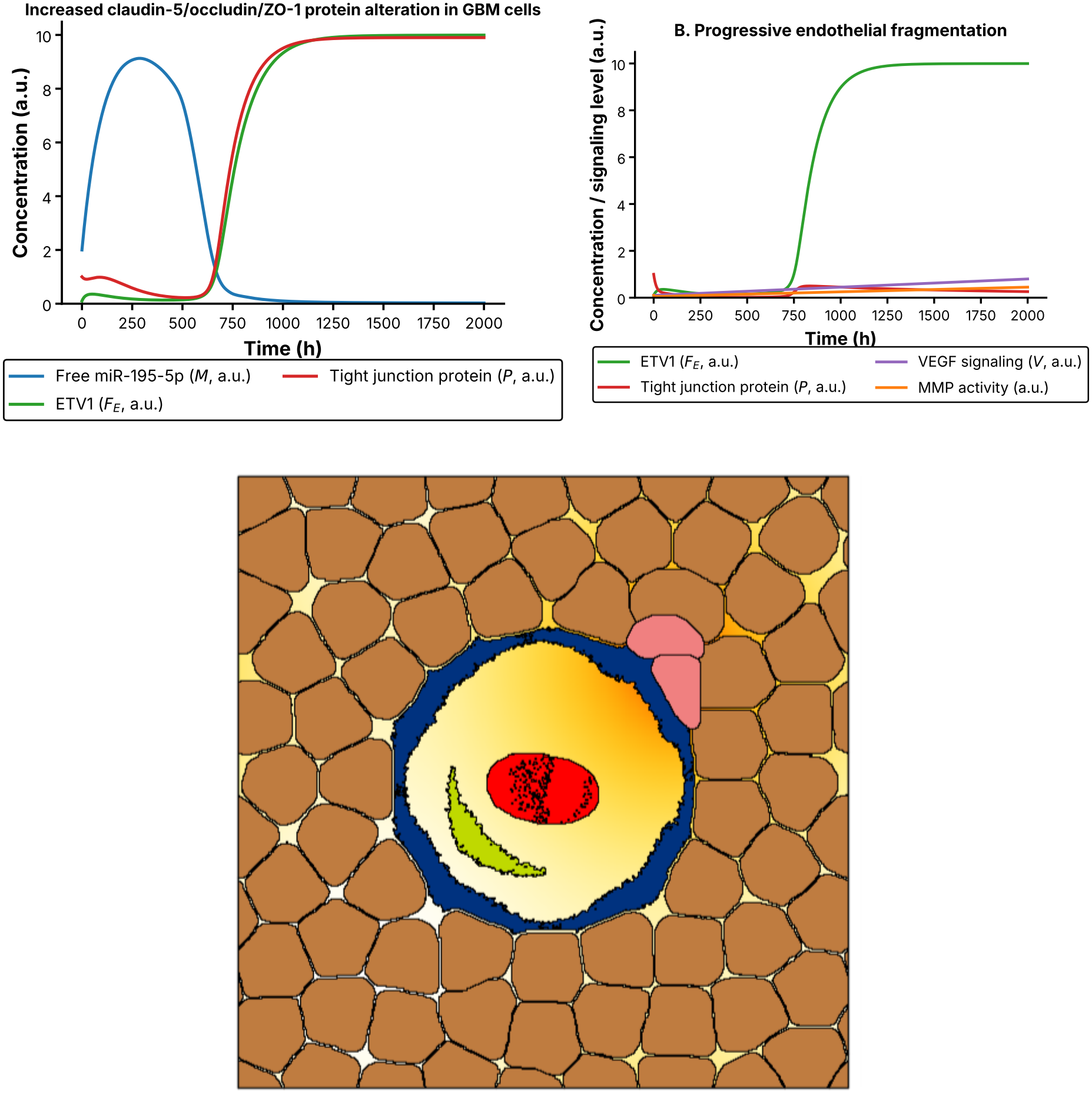
Modeled competition between the EV-circRNA-miRNA-ETV1 barrier-stabilizing arm and VEGF/MMP/ROS driven degradation at the GBM endothelium, interpreted against human endothelial BTB findings in which GBM spheroids or GSC secretomes alter claudin-5/occludin/ZO-1 organization and TEER in opposite directions depending on model context (Mathew-Schmitt et al., 2024; Sica et al., 2025). (A) Increased claudin-5/occludin/ZO-1 protein alteration in GBM cells: Rising circRNA_001160 sequesters free miR-195-5p, de-repressing ETV1 (F_E_) and raising tight-junction protein expression; barrier integrity falls only once VEGF and MMP inputs exceed this compensatory capacity. (B) Progressive endothelial fragmentation. (C) GBM-afflicted endothelial/perivascular state in Morpheus spatial simulation of the corresponding endothelial morphology: progressive endothelial fragmentation and loss of cohesive tight junction architecture accompany GBM cell (pink) approach toward the perivascular space, consistent with the simulated decline in claudin-5, occludin, and ZO-1

The simulated decline in claudin-5, occludin, and ZO-1 in proportion to circRNA load matches GBM experimental data showing VEGF-dependent occludin phosphorylation, MMP-mediated degradation of all three tight junction proteins, and measurable reductions in transendothelial electrical resistance (Thakur et al., 2022). Morpheus spatial simulations showing progressive endothelial fragmentation with increasing EV burden visually reproduce the same disorganization of tight junctions reported in glioma vessels.

### 3.4 Immune-Driven Angiogenic Remodeling and BBB Destabilization in GBM

Parameter comparisons between healthy and GBM states showed 4-fold increases in TAM recruitment, 5-fold increases in M2-like polarization, and 40-fold increases in IL-33 inflammatory signaling (De Boeck et al., 2020) (Fig. 4). These ratios follow from the imposed healthy and GBM parameter sets in Table 1 and are stated for reference rather than as model predictions. The M2 enrichment modeled here is consistent with clinical tissue data confirming M2 macrophage enrichment in GBM relative to adjacent normal brain, with hypoxia-driven HIF-1*α* upregulation, VEGF secretion, and PI3K/Akt/Nrf2 activation identified as the driving mechanism (Maybee et al., 2022). The spatial distribution of MDMs in the model, concentrated near vessels, matches quantitative immunofluorescence data showing that MDMs are positioned closer to vessels than microglia and that cell density is significantly higher in perivascular niche regions (Raychaudhuri et al., 2011).

**Figure 4:**
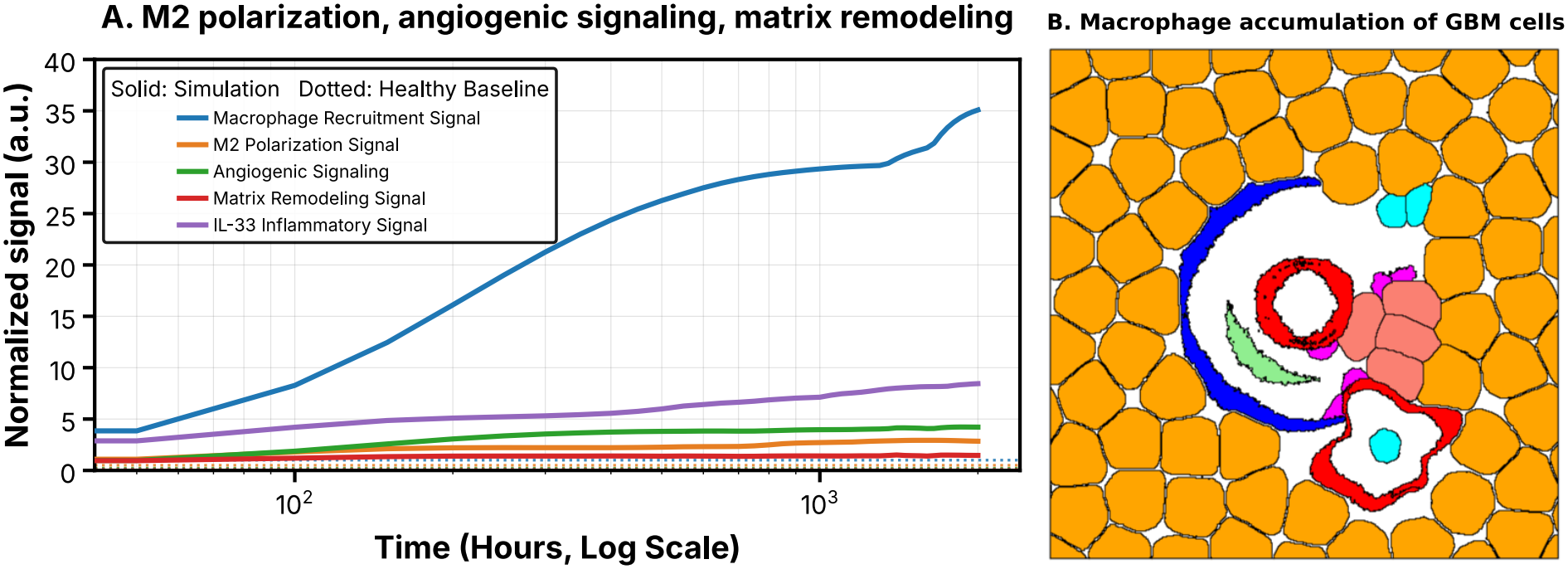
Modeled immune-driven angiogenic remodeling and vascular destabilization in the GBM microenvironment, with VEGF-mediated endothelial remodeling consistent with human iBCEC–GBM spheroid BTB co-culture observations (Mathew-Schmitt et al., 2024). (A) ODE-simulated dynamics of macrophage recruitment, M2 polarization, angiogenic signaling, matrix remodeling (MMP-2/MMP-9), and IL-33 inflammatory signaling over time, relative to healthy baselines (dotted lines). All five signals rise progressively above baseline, with macrophage recruitment showing the earliest and steepest increase, followed by sustained elevation in angiogenic and IL-33 signaling and a later rise in M2 polarization and matrix remodeling. (B) Morpheus spatial simulation showing the resulting tissue-level consequences: bone marrow-derived macrophages (salmon) accumulate at the perivascular niche alongside the GBM cell (magenta), promoting formation of an irregular, leaky secondary capillary structure (cyan lumen, red endothelium) budding from the original vessel. Microglia (cyan, top) are displaced to the periphery, while astrocyte end feet (blue) retract asymmetrically, collectively facilitating continued GBM invasion along the remodeled vasculature.

The modeled 45-fold increase in MMP-2/MMP-9 activity corresponds to immunohistochemical findings across 65 human glioma specimens in which MMP-2 and MMP-9 expression intensified with malignancy grade and MMP-9 staining was particularly dense at the invasive tumor margin (Dubinski et al., 2016). The associated BBB opening seen in simulations reflects experimental work showing that microglia-secreted MMPs cause retraction of astrocytic end feet and permit immune cell migration from perivascular spaces into the neuropil, with MMP-2 and MMP-9 sharing a zinc-binding domain and both implicated in glioma invasion (Lindau et al., 2013).

The human BBB/BTB studies added here refine the interpretation of these simulations. Mathew-Schmitt et al. support the disruption arm of the model by showing that GBM spheroids can rapidly reduce iBCEC barrier integrity and redistribute tight-junction proteins, while Sica et al. support a counter-regulatory or niche-specific tightening arm in which selected patient-derived GSC secretomes increase CLDN5 and TEER through RAGE-pERK/ERK signaling (Mathew-Schmitt et al., 2024; Sica et al., 2025). In the present TMAO framework, these findings justify modeling BBB failure as a state transition rather than as a monotonic leak variable: systemic TMAO and ROS can prime the endothelium, but whether the local vessel segment tightens, or leaks between states depends on GBM secretome composition, VEGF concentration, EV/circRNA cargo, and immune-MMP burden.

The same modeling of 40-fold elevation in IL-33 signaling is consistent with experimental findings in human glioma specimens and murine models showing that IL-33 expression correlates with increased tumor-associated macrophages, monocytes, and microglia, and that loss of nuclear IL-33 suppresses glioma growth and improves survival (Jackson et al., 2025). Morpheus spatial simulations showing tumor cells growing between endothelial cells and astrocytes, with microglia concentrated at the invasive edge, reproduce the perivascular architecture described in these experimental models (Maybee et al., 2022; Thakur et al., 2022).

### 3.5 Bistability with hysteresis, TMAO lowering and phase state

Numerically integrating the full system from a healthy initial condition and from a damaged initial condition at identical TMAO and VEGF-drive values confirms two distinct, coexisting stable states: composite tight-junction integrity

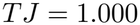

from the healthy start versus

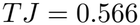

from the damaged start, at

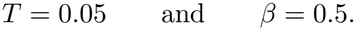

Converting these values to transendothelial electrical resistance (TEER) via Eq. (3), with TEER_0_ = 1295 Ω · cm^2^, gives

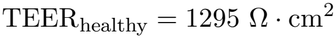

And

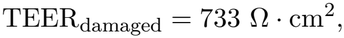

corresponding to the ratio

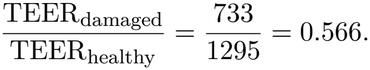

This falls inside the Mathew–Schmitt benchmark ratio of 0.54–0.58, in which TEER decreased from approximately 1313 Ω · cm^2^ to 712–762 Ω · cm^2^. Because Eq. (3) makes TEER proportional to TJ, this ratio is the composite tight-junction ratio itself rather than an independent prediction; what the benchmark constrains is the scale factor TEER_0_, and what the model supplies is the TJ ratio that reproduces the measured drop.

The RAGE branch integrates exactly to its analytic steady state,

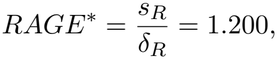

confirming that the governing equation is well posed and produces a stable, non-zero tightening contribution to claudin-5 production.

Sweeping the angiogenic drive *β* upward from a healthy initial state and downward from a damaged initial state locates the saddle-node fold at the values plotted in Fig. 5B; at the three levels quoted in the text these are

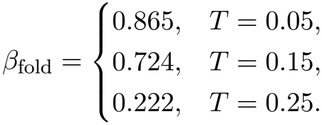

Thus, increasing TMAO shifts the failure threshold toward progressively lower VEGF drive. This result directly supports the central claim of the Abstract rather than merely asserting it.

**Figure 5:**
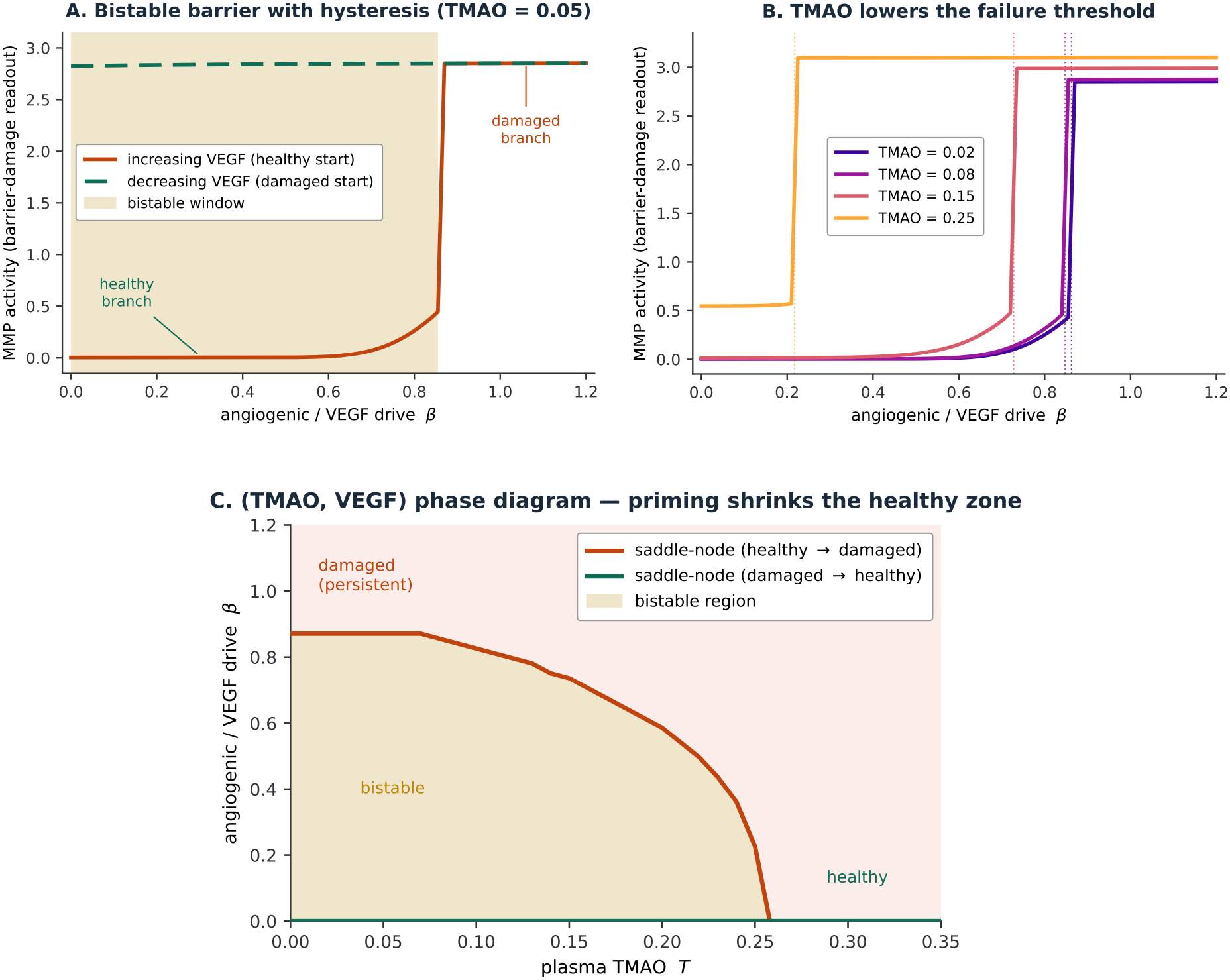
(A) Bistable barrier response with hysteresis in the human prefrontal-cortex GBM capillary model. Sweeping the angiogenic/VEGF drive β upward from an intact initial state (solid) holds the barrier on the low-damage branch until a saddle-node at β ≈ 0.86, where it switches abruptly to the high-damage branch; sweeping β back down (dashed) the degraded branch persists to near β ≈ 0. The two branches coexist across almost the entire range (shaded), the defining signature of bistability. We report this as hysteretic persistence within the model rather than as biological irreversibility, because the model omits pericyte recoverage, junction reassembly and vascular normalization. MMP activity is used as the barrier-damage read-out; plasma TMAO T = 0.05. (B) TMAO-driven oxidative priming lowers the barrier-failure threshold. As plasma TMAO T increases, the saddle-node (fold) at which the intact barrier state is lost moves to progressively lower angiogenic drive β (β_fold_ ≈ 0.87, 0.85, 0.74, 0.23 for T = 0.02, 0.08, 0.15, 0.25), and above T ≈ 0.26 the intact state ceases to exist. This is the quantitative form of the central hypothesis: systemic TMAO lowers the angiogenic and proteolytic burden required to overwhelm the barrier-stabilizing arm. (C) Two-parameter phase diagram of barrier state in the (plasma TMAO T, angiogenic drive β) plane. The saddle-node boundary (solid) separates a region where an intact barrier state exists from one where only the degraded state is stable; the shaded band is the bistable region. Increasing TMAO contracts the intact/healthy zone, which vanishes near T ≈ 0.26. This single diagram replaces the earlier fixed healthy-versus-GBM comparison and makes the contribution of systemic TMAO explicit and attributable. Because the reverse fold lies at β ≈ 0 in the present parameterization, the damaged branch is self-sustaining at zero angiogenic drive; Eq. (51) gives the loop-gain condition under which this would not occur, and we report the present behaviour as model-structural rather than as a prediction of biological irreversibility.

Above approximately

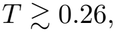

the healthy state is abolished for every value of *β* tested. Therefore, within the modeled parameter space, sufficiently high TMAO eliminates the healthy barrier state entirely, independent of VEGF burden.

## 4 Conclusion

### 4.1 Gut–Liver Axis Derived TMAO Influx Into Surrounding Astrocyte End Feet causing Edema and Consequent Injury

Simulation of the gut–liver–brain axis demonstrated that elevated plasma trimethylamine N-oxide (TMAO), generated from dietary precursors by gut microbiota, impairs mitochondrial antioxidant defenses in astrocytes. Modeled antioxidant capacity declined from a healthy baseline of 0.8 to 0.3 under GBM conditions, mirroring experimental evidence of neuronal senescence, mitochondrial abnormalities, and elevated reactive oxygen species (ROS) production following TMAO exposure. This oxidative burden drives an aberrant redistribution of aquaporin-4 (AQP4), selectively depleting the perivascular isoform responsible for anchoring AQP4 at astrocyte end-feet. Loss of AQP4 polarization at the gliovascular interface impairs glymphatic water clearance and weakens BBB stability, consistent with immunofluorescence data from human GBM tissue showing near-complete absence of AQP4ex in tumoral regions alongside delocalization of canonical isoforms.

Concurrently, GBM-derived lactate was modeled as an inducer of AQP1 upregulation in tumor cells, increasing interstitial water export. This creates a dual aquaporin imbalance: elevated AQP1-mediated water influx into the interstitium combined with diminished AQP4-mediated clearance at perivascular end-feet. The resulting edema accumulation caused simulated astrocyte end-feet swelling and compression of perivascular spaces, consistent with spatial Morpheus outputs and experimental work demonstrating that AQP1 overexpression in C6 rat glioma cells significantly increases both cell viability and migratory capacity.

### 4.2 Tight Junction Degradation in Endothelial Cells Due to Influx of Extracellular Vesicles Containing Pathogenic circRNA in GBM

ODE modeling captured the sequential dynamics of GBM-derived extracellular vesicle (EV) delivery of pathogenic circRNAs into endothelial cells. Once internalized, circRNAs function as competitive endogenous RNAs, sequestering free miRNAs and thereby disinhibiting oncogenic targets that suppress tight junction protein synthesis. The model demonstrated a progressive decline in claudin-5, occludin, and ZO-1 expression as a function of increasing circRNA burden, consistent with experimental findings that GBM-derived exosomes carry circRNAs capable of sponging tumor-suppressive miRNAs and transferring chemotherapy resistance between GBM cell populations. The specific role of circRNA–miRNA axes at the BBB is further supported by evidence that PTBP1-induced circRNA_001160 sponges miR-195-5p to upregulate ETV1, a transcriptional regulator of tight junction proteins in glioma endothelial cells. Complementary Morpheus spatial simulations reproduced progressive endothelial fragmentation under increasing EV burden, visually recapitulating the disorganization of tight junctions observed in glioma vessel histology. Loss of endothelial cohesion at the BBB ultimately promotes paracellular permeability and facilitates GBM invasion of the perivascular space.

### 4.3 Immune-Driven Angiogenic Remodeling and BBB Destabilization in GBM

Comparative parameter analysis between healthy and GBM states revealed marked upregulation of immune and angiogenic signaling in the tumor microenvironment. Simulated tumor-associated macrophage (TAM) recruitment increased fourfold, M2 macrophage polarization increased fivefold, and IL-33 signaling increased fortyfold relative to healthy baseline values. These findings are consistent with clinical tissue data confirming M2 macrophage enrichment in GBM, where hypoxia-driven HIF-1*α* upregulation, VEGF secretion, and PI3K/Akt/Nrf2 activation have been identified as the principal driving mechanisms. Spatially, modeled monocyte-derived macrophages (MDMs) concentrated near vessels, recapitulating quantitative immunofluorescence data showing that MDMs are preferentially positioned in perivascular niche regions at higher densities than resident microglia.

Matrix metalloproteinase (MMP) activity, specifically MMP-2 and MMP-9, was elevated forty-five-fold in GBM simulations relative to healthy conditions. This is in close agreement with immunohistochemical findings across human glioma specimens in which MMP-2 and MMP-9 expression intensified with increasing malignancy grade, with particularly dense MMP-9 staining observed at the invasive tumor margin. Microglia-secreted MMPs were shown to cause retraction of astrocytic end-feet and permit immune cell migration from perivascular spaces into the neuropil. Elevated IL-33 signaling, modeled at fortyfold above baseline, is further corroborated by experimental evidence that IL-33 expression correlates with increased infiltration of tumor-associated immune cells and that loss of nuclear IL-33 suppresses glioma growth and improves survival. Morpheus spatial simulations depicting tumor cells inserting between endothelial cells and astrocytes, with microglia concentrated at the invasive edge, are consistent with the perivascular architecture described in xenotransplantation models of GBM invasion.

### 4.4 Integrative Summary

Taken together, the model predicts that GBM-associated barrier state emerges from competition between TMAO/ROS-, VEGF- and immune/MMP-mediated damage and the endothelial circRNA– miRNA–TF/RAGE programs that preserve tight-junction expression. The convergence of these pathways on the perivascular niche produces the floppy, permeable vasculature characteristic of GBM and creates conditions that support further invasion. The nodes the model identifies – TMAO biosynthesis, AQP1/AQP4 regulation, EV circRNA cargo and MMP-driven matrix remodeling – should be regarded as hypothesis-generating targets for experimental testing rather than as validated therapeutic strategies; experimental validation is required before any dietary or microbiome-targeted intervention can be inferred.

## Author Contributions

Conceptualization, C.G.K.; methodology, C.G.K. and A.B.D.; data curation, C.G.K. and A.B.D; writing—original draft preparation, A.B.D. and C.G.K.; writing—review and editing, C.G.K., A.B.D., A.B. and S.B.; visualization, A.B.D. and C.G.K; supervision, C.G.K.; project administration, C.G.K.; funding acquisition, C.G.K. All authors have read and agreed to the published version of the manuscript.

## Funding

This research is funded by internal funds from the Department of Bioengineering, Grainger College of Engineering, University of Illinois Urbana-Champaign, IL, USA.

## Data accessibility

All equations, parameter files (Supplementary Table S2), Morpheus XML, plotting scripts, and a versioned code release has been archived at https://doi.org/10.5281/zenodo.24268084 to reproduce Figures 2–5. GitHub’s Open Data Collection: https://github.com/AtharvaBD/Morpheus_GBM_BBBCellDoc/ repository.

^**\***^**Supplementary Tables** All symbols and units are reported in Supplementary Table S1. All Morpheus parameters and specific values have been reported in Supplementary Table S3.

## Abbreviation Definition

a.u.: arbitrary units
ANGPT2: angiopoietin-2 (Ang-2)
AQP1: aquaporin-1
AQP4: aquaporin-4
AQP4ex: translational readthrough/extended AQP4 isoform
AQP4_*pv*_: perivascular AQP4 model state/pool
BBB: blood-brain barrier
BMDM: bone marrow-derived macrophage
BTB: blood-tumor barrier
CCL2: C-C motif chemokine ligand 2
CCR2: C-C motif chemokine receptor 2
ceRNA: competitive endogenous RNA
circRNA: circular RNA
CNS: central nervous system
CPM: cellular Potts model
CLDN5 / C5: claudin-5 / claudin-5 model state
CSF: cerebrospinal fluid
CSF1: colony-stimulating factor 1
CX3CL1 / CX3CR1: C-X3-C motif chemokine ligand 1 / receptor 1
CXCL12 / CXCR4: C-X-C motif chemokine ligand 12 / receptor 4
DAPC: dystrophin-associated protein complex
Dp71: dystrophin isoform Dp71 (71 kDa)
ECM: extracellular matrix
EGF: epidermal growth factor
ERK / pERK: extracellular signal-regulated kinase / phosphorylated ERK
ETV1: ETS variant transcription factor 1
EV: extracellular vesicle
FLI1: friend leukemia integration 1 transcription factor
FMO3: flavin-containing monooxygenase 3
GBM: glioblastoma
GLUT1: glucose transporter 1
GSC: glioblastoma stem cell
hCMEC/D3: human cerebral microvascular endothelial cell line D3
HIF-1*α*: hypoxia-inducible factor-1 alpha
HSF2: heat shock transcription factor 2
iBCEC: induced-pluripotent-stem-cell-derived brain capillary endothelial-like cell
I*κ*B: inhibitor of *κ*B
IL-1*β*, IL-4, IL-6, IL-10, IL-33: interleukin-1 beta, -4, -6, -10, -33
M2-like: model index representing an M2-like TAM polarization program
MDM: monocyte-derived macrophage
MDSC: myeloid-derived suppressor cell
MIF: macrophage migration inhibitory factor
miRNA: microRNA
MMP-2 / MMP-9: matrix metalloproteinase-2 / -9
NF-*κ*B: nuclear factor kappa B
NLRP3: NLR family pyrin domain containing 3
NOX4: NADPH oxidase 4
NRF2 / KEAP1: nuclear factor erythroid 2-related factor 2 / Kelch-like ECH-associated protein
OCLN: occludin
ODE: ordinary differential equation
PDE: partial differential equation
PDGF: platelet-derived growth factor
PTBP1: polypyrimidine tract-binding protein 1
PI3K / Akt: phosphoinositide 3-kinase / protein kinase B signaling
PVS: perivascular space
RAGE: receptor for advanced glycation end products
ROS: reactive oxygen species
SDF-1: stromal cell-derived factor 1 (CXCL12)
SOD / SOD2: superoxide dismutase / mitochondrial superoxide dismutase 2
TAM: tumor-associated macrophage
TCA: tricarboxylic acid cycle
TEER: transendothelial electrical resistance
TF: transcription factor
TGF-*β*: transforming growth factor beta
TJ: composite tight-junction integrity (model state, dimensionless)
TJP: tight-junction protein
TME: tumor microenvironment
TNF-*α*: tumor necrosis factor alpha
TMA: trimethylamine
TMAO: trimethylamine N-oxide
TMZ: temozolomide
Treg: regulatory T cell
USP1: ubiquitin-specific protease 1
VEGF: vascular endothelial growth factor
ZO-1 / ZO1: zonula occludens-1 / ZO-1 model state

## Competing interests

We declare we have no competing interests.

## Notes

https://doi.org/10.5281/zenodo.24268084

https://github.com/AtharvaBD/Morpheus_GBM_BBBCellDoc/

### Competing Interest Statement

The authors have declared no competing interest.

### Summary of Updates

Title has been changed: Modeling Trimethylamine N-oxide-Mediated Capillary Blood Brain Barrier Degradation in Glioblastoma

