## Supplemental Table 1 and 2 for "Modeling Trimethylamine N-oxide-Mediated Blood-Brain Barrier Capillary Degradation in Glioblastoma"

### Supplementary Table S1. Symbols, definitions and units

Multi-letter upright symbols denote named molecular species or composite indices; italic single letters denote scalar model states. Subscripts distinguish compartment (*pv*, perivascular), role (*ox*, antioxidant; *ang*, angiogenic; *act*, activated) and reference values (0, base, target). Quantities marked “normalized” are dimensionless and scaled to their healthy baseline unless a physical calibration is stated.

#### S1.1 Core barrier and benchmarking variables

| Symbol | Definition | Units |
| --- | --- | --- |
| $T(t)$ | systemic TMAO exposure drive | normalized |
| $H(t)$ | hypoxia state | normalized |
| $V(t)$ | VEGF/angiogenic drive in the barrier module; $V(t) \equiv A_{\mathrm{ang}}(t)$ in the closed loop | normalized |
| $A_{\mathrm{ox}}(t)$ | mitochondrial antioxidant capacity | normalized |
| $\mathrm{CLDN5}(t)$ | claudin-5 state | normalized |
| $\mathrm{OCLN}(t)$ | occludin state | normalized |
| $\mathrm{ZO1}(t)$ | ZO-1 state | normalized |
| $\mathrm{TJ}(t)$ | composite tight-junction integrity, Eq. (1) | dimensionless |
| $w_C, w_O, w_Z$ | tight-junction component weights, $w_C + w_O + w_Z = 1$ | dimensionless |
| $P_{\mathrm{BBB}}(t)$ | effective BBB/BTB permeability | normalized |
| $\mathrm{TEER}(t)$ | transendothelial electrical resistance | $\Omega \cdot \mathrm{cm}^2$ |
| $\mathrm{TEER}_0$ | resistance scale factor, set from the iBCEC benchmark | $\Omega \cdot \mathrm{cm}^2$ |
| $R(t)$ | ROS burden | normalized |
| $E_{\mathrm{EV}}(t)$ | extracellular vesicle input to endothelial cells | normalized |
| $\mathrm{MMP}(t)$ | matrix metalloproteinase/remodeling activity | normalized |
| $\mathrm{RAGE}(t)$ | RAGE receptor state | normalized |
| $\Phi_{\mathrm{RAGE}}$ | RAGE-dependent claudin-5 production flux | $\mathrm{CLDN5}\,\mathrm{h}^{-1}$ |
| $\beta$ | exogenous angiogenic/VEGF drive; continuation parameter | dimensionless |
| $\lambda_{\mathrm{TJ}}, \lambda_{\mathrm{VEGF}}, \lambda_{\mathrm{EV}}, \lambda_{\mathrm{TMAO}}$ | permeability mapping coefficients in Eq. (2) | dimensionless |

#### S1.2 TMAO–ROS–aquaporin–edema variables

| Symbol | Definition | Units |
| --- | --- | --- |
| [TMAO] | TMAO exposure, written as the normalized drive $T(t)$ throughout | normalized |
| [ROS] | ROS burden, written as $R(t)$ throughout | normalized |

| Symbol | Definition | Units |
|---|---|---|
| $A_{\mathrm{ox}}$ | effective antioxidant capacity; a state variable, not a fixed parameter | normalized |
| $\delta_{R0}$ | antioxidant-independent basal ROS clearance | $\mathrm{h}^{-1}$ |
| $[\mathrm{AQP4}]$ | total AQP4 expression state | normalized |
| $[\mathrm{AQP4}_{pv}]$ | perivascular AQP4 pool; $= f_{\mathrm{pol}}[\mathrm{AQP4}]$ | normalized |
| $[\mathrm{AQP4}_0]$ | physiological perivascular AQP4 reference | normalized |
| $f_{\mathrm{pol}}$ | fraction of AQP4 that is perivascularly polarised; 1 fully end-foot, 0 fully mislocalised | dimensionless, $[0, 1]$ |
| $[\mathrm{AQP1}]$ | tumor-cell AQP1 expression state | normalized |
| $[\mathrm{Lactate}]$ | lactate, used as the hypoxic metabolic proxy driving AQP1 | normalized |
| $W$ | water content (swelling) of the end-foot compartment | normalized |
| $A_m$ | membrane area | $\mu\mathrm{m}^2$ |
| $\Omega_0$ | reference compartment volume | $\mu\mathrm{m}^3$ |
| $L_p$ | hydraulic conductivity of the membrane | $\mu\mathrm{m}\,\mathrm{Pa}^{-1}\mathrm{h}^{-1}$ |
| $L_{pv}$ | perivascular permeability to solute/volume flow | $\mu\mathrm{m}\,\mathrm{Pa}^{-1}\mathrm{h}^{-1}$ |
| $L_p^0, a_1, a_4, a_{pv}$ | baseline and aquaporin-dependent conductivity coefficients | as for $L_p$ |
| $\sigma$ | reflection coefficient (solvent drag) | dimensionless |
| $\mathcal{R}$ | universal gas constant | $\mathrm{J}\,\mathrm{mol}^{-1}\mathrm{K}^{-1}$ |
| $T_{\mathrm{abs}}$ | absolute temperature; distinct from the TMAO drive $T(t)$ | K |
| $\Delta c$ | solute concentration difference across the membrane | $\mathrm{mol}\,\mu\mathrm{m}^{-3}$ |
| $\Delta P_0$ | initial hydrostatic pressure difference | Pa |
| $k_{el}$ | elastic stiffness of the membrane | Pa |
| $A_{\mathrm{base}}$ | astrocyte baseline target area | $\mu\mathrm{m}^2$ |
| $A_{\mathrm{target}}$ | edema-adjusted astrocyte target area, Eq. (26) | $\mu\mathrm{m}^2$ |
| $\alpha_W$ | edema-to-target-area coupling, chosen so $\alpha_W W$ is an area | $\mu\mathrm{m}^2$ per unit $W$ |
| $k_1 \ldots k_{14}$ | kinetic and coupling constants of the TMAO–ROS–aquaporin module; values in Table S2 | $\mathrm{h}^{-1}$ unless stated |

*Removed from the previous version of this table:* $\mathcal{E}(t)$, listed as the edema state, which the manuscript writes as $W$; $V_{\mathrm{base}}, V_{\mathrm{target}}$ in $\mu\mathrm{m}^3$, superseded by $A_{\mathrm{base}}, A_{\mathrm{target}}$ in $\mu\mathrm{m}^2$ because the lattice is two-dimensional and carries no slab thickness; $H_{\mathrm{in}}$ and $\Delta\Pi$, which belong to the intermediate flux steps superseded by Eq. (25); and [SOD], which the ROS balance now represents through $A_{\mathrm{ox}}$.

#### S1.3 circRNA–miRNA–transcription-factor variables

| Symbol | Definition | Units |
|---|---|---|
| $C$ | intracellular circRNA | normalized |

| Symbol | Definition | Units |
| --- | --- | --- |
| $M$ | free cognate miRNA | normalized |
| $X$ | circRNA–miRNA sponge complex | normalized |
| $C_{1160}$ | circRNA_001160, the ETV1-protective branch | normalized |
| $M_{195}$ | free miR-195-5p, which represses ETV1 | normalized |
| $C_{\mathrm{USP1}}$ | circ-USP1, the FLI1-protective branch | normalized |
| $M_{194}$ | free miR-194-5p, which represses FLI1 | normalized |
| $F_E$ | ETV1 state; activates tight-junction protein production | normalized |
| $F_F$ | FLI1 state; activates tight-junction protein production | normalized |
| $w_E, w_F$ | weights of the ETV1 and FLI1 branches, $w_E + w_F = 1$ | dimensionless |
| $P_i$ | tight-junction protein state, $i \in \{\mathrm{CLDN5}, \mathrm{OCLN}, \mathrm{ZO1}\}$ | normalized |
| $D_i(P_i)$ | protein-specific VEGF/MMP/ROS loss terms | $\mathrm{h}^{-1}$ |
| $E_{\mathrm{EV}}$ | extracellular EV input | normalized |
| $s_E$ | constant EV source rate | $\mathrm{h}^{-1}$ |
| $k_{up}$ | endothelial EV uptake rate | $\mathrm{h}^{-1}$ |
| $\delta_E$ | EV decay rate | $\mathrm{h}^{-1}$ |
| $k_f, k_r$ | circRNA–miRNA association and dissociation rates | $\mathrm{h}^{-1}$ |
| $\alpha_{miR}$ | constitutive miRNA production rate | $\mathrm{h}^{-1}$ |
| $\delta_{miR}$ | miRNA decay rate | $\mathrm{h}^{-1}$ |
| $\delta_C$ | circRNA decay rate | $\mathrm{h}^{-1}$ |
| $\delta_X$ | loss of the circRNA–miRNA complex | $\mathrm{h}^{-1}$ |
| $\kappa$ | fraction of miRNA recycled intact on complex turnover | dimensionless, $[0, 1]$ |
| $K_E, K_F, n_E, n_F, n_T$ | Hill constants and exponents of the transcription-factor and tight-junction responses | normalized; dimensionless |
| $s_R, \delta_R$ | GSC-secretome RAGE production and clearance rates | $\mathrm{h}^{-1}$ |
| $k^0_{\mathrm{CLDN5}}, k_R, K_R, n_R$ | basal and RAGE-dependent claudin-5 production constants | CLDN5 $\mathrm{h}^{-1}$; dimensionless |

*Removed:* $X_{1160}$ and $X_{\mathrm{USP1}}$, the branch-specific complexes, which are not carried as separate states — both axes are represented through the generic $C$, $M$, $X$ system of Eqs. (28)–(30); the separate $miR$ row, which duplicated $M$; and $\sigma_E \xi(t)$, the stochastic fluctuation term, which the model does not contain. EV input is deterministic (Eq. 27).

#### S1.4 Immune and angiogenic module

| Symbol | Definition | Units |
| --- | --- | --- |
| $G(t)$ | aggregate GBM pro-tumor signaling source | normalized |
| $s_G, \delta_G$ | GBM source production and clearance rates | $\mathrm{h}^{-1}$ |
| $N_{\mathrm{TAM}}(t)$ | tumor-associated macrophage recruitment index | normalized |
| $N_{\mathrm{max}}$ | recruitable TAM pool ceiling | normalized |

| **Symbol** | **Definition** | **Units** |
| --- | --- | --- |
| $M_{2L}(t)$ | M2-like polarization index | normalized |
| $C_{\text{cyt}}(t)$ | aggregate anti-inflammatory cytokine drive (IL-4, IL-10, TGF-$\beta$) | normalized |
| $A_{\text{ang}}(t)$ | angiogenic signaling | normalized |
| $E_{\text{act}}(t)$ | endothelial activation | normalized |
| $I_{33}(t)$ | IL-33 inflammatory signaling | normalized |
| $g_X(x)$ | bounded activating response, Eq. (41), $X \in \{A, N, M, H, R\}$ | dimensionless |
| $K_X, n_f$ | half-saturation constants and Hill exponent of $g_X$ | normalized; dimensionless |
| $s_{\text{TAM}}, \delta_T$ | TAM recruitment and turnover rates | $\text{h}^{-1}$ |
| $\alpha_{\text{M2}}, \delta_{\text{M2}}$ | M2 polarization and reversion rates | $\text{h}^{-1}$ |
| $k_{AH}, \delta_A$ | hypoxia-to-angiogenic gain and angiogenic clearance rate | $\text{h}^{-1}$ |
| $\alpha_E, \delta_E$ | endothelial activation and return-to-quiescence rates | $\text{h}^{-1}$ |
| $k_{PA}, k_{PH}, \delta_P$ | macrophage- and hypoxia-driven MMP production, and MMP inactivation | $\text{h}^{-1}$ |
| $H_0, k_H, \delta_H$ | basal hypoxia, MMP-to-hypoxia gain, and hypoxia clearance | $\text{h}^{-1}$ |
| $s_{I33}, \delta_{I33}$ | IL-33 production and clearance rates | $\text{h}^{-1}$ |
| $k_{R,N}$ | oxidative priming of TAM recruitment; the route by which TMAO enters the immune arm | dimensionless |
| $k_{R,E}$ | oxidative enhancement of endothelial EV uptake | dimensionless |
| $\Lambda$ | MMP–hypoxia loop gain on the upper branch, Eq. (45) | dimensionless |

### Supplementary Table S2. Numerical and spatial model parameters

Values are those recorded in the model XML files and the project parameter table. Parameters whose value differs between figures are listed with the figure to which each value applies.

#### S2.1 Lattice, time and numerical scheme

| Parameter | Value | Note |
| --- | --- | --- |
| Lattice class and size | square, $500 \times 500$ nodes | two-dimensional |
| Node length | 1 $\mu$m/node | domain 500 $\mu$m square |
| Slab thickness | none | cell constraints are areas in $\mu m^2$ |
| Boundary conditions | periodic in $x$ and $y$ | |
| Neighbourhood order | 2 | |
| StopTime | 6667 MCS | |
| Time mapping | 3.33 $\mathrm{MCS\,h^{-1}}$ | 2000 h simulated |
| Logger interval | 5 MCS | |
| PDE scheme | explicit Euler | |
| ODE scheme | Runge–Kutta 4, $\Delta t = 0.1$ | system time-scaling 0.1 |
| Random seed | none set | runs are deterministic |
| Replicates | 1 per condition | no replicate ensemble |

**Authors: confirm the node length and time mapping before submission.** The project parameter table of 22 November records NodeLength = 0.1 $\mu$m/node and 0.3 $\mathrm{MCS\,h^{-1}}$. Those two values make the domain 50 $\mu$m square and the astrocyte 30 $\mu m^2$ (6.2 $\mu$m across), and give an end time of 22 223 h, none of which agree with the same table's derived rows (500 $\mu$m, 2000 h) or with $A_{\mathrm{base}} = 3000$ nodes as an astrocyte domain. The self-consistent pair is given above.

#### S2.2 Diffusing fields

| Field | Coefficient | Recorded unit | Source term |
| --- | --- | --- | --- |
| $O_2$ | 4 | $\mathrm{node^2\,MCS^{-1}}$ | radial Gaussian about the vessel centre |
| VEGF | 0.3 | $\mu\mathrm{m^2\,h^{-1}}$ | GBM-proportional, angiogenesis-modulated |
| EV | 10 (Figs. 1–3); 50 (Fig. 4) | $\mathrm{node^2\,MCS^{-1}}$ | constant increment $\sigma_E$ at GBM cells |
| TMAO | 2 | $\mathrm{node^2\,MCS^{-1}}$ | radial Gaussian source |
| MMP | 0.08 | $\mu\mathrm{m^2\,h^{-1}}$ | per-cell, not a spatial field |
| $\sigma_E$ | 0.005 (Figs. 1–3); 0.01 (Fig. 4) | concentration per step | EV field increment |

**Authors: unify these units before submission.** Three coefficients are recorded in $\mathrm{node^2\,MCS^{-1}}$ and two in $\mu\mathrm{m^2\,h^{-1}}$, so as listed the five are not comparable. Converting with $\mu\mathrm{m^2\,h^{-1}} = \mathrm{node^2\,MCS^{-1}} \times (\text{node length})^2 \times$

(MCS per hour), and checking that oxygen is the fastest field and MMP among the slowest, will show whether the node-based entries were written assuming a node length of 1 $\mu$m.

#### S2.3 Endothelial ODE parameters

| Par. | Value | Par. | Value | Par. | Value |
|---|---|---|---|---|---|
| $k_{up}$ | 0.1 | $k_f$ | 0.1 | $k_r$ | 0.01 |
| $\delta_C$ | 0.005 | $\alpha_{miR}$ | 0.1 | $\delta_{miR}$ | 0.01 |
| $\delta_X$ | 0.05 | $\alpha_P$ | 0.1 | $\delta_P$ | 0.01 |
| $K_{\text{hill}}$ | 1 | $n_{\text{hill}}$ | 2 | $\alpha_{F_E}$ | 0.1 |
| $K_{195}$ | 1 | $n_E$ | 2 | $\delta_{F_E}$ | 0.01 |
| $K_{\text{TJ}}$ | 1 | $n_T$ | 2 | $k_{\text{MMP}}$ | 0.3 |
| $k_V$ | 0.3 | $\delta_E$ | 0.005 | | |

*Initial conditions:* $C = 0$, $M = 2.0$, $X = 0$, $P_i = 1.0$, $F_E = 0.1$, $V = 0.1$, $\text{MMP} = 0.1$, $E_{\text{EV}} = 0$.

#### S2.4 Astrocyte ODE parameters

| Par. | Value | Par. | Value | Par. | Value |
|---|---|---|---|---|---|
| $k_1$ | 0.15 | $k_2$ | 0.1 | $k_3$ | 0.08 |
| $k_4$ | 0.03 | $k_5$ | 0.08 | $k_6$ | 0.03 |
| $k_7$ | 0.1 | $k_9$ | 0.08 | $k_{10}$ | 0.03 |
| $k_{11}$ | 0.1 | $k_{12}$ | 0.08 | $k_{13}$ | 0.03 |
| $k_{14}$ | 0.008 | $\beta_{\text{clear}}$ | 0.45 | $[\text{AQP4}_0]$ | 1 |
| $\alpha_W$ | 400 | $A_{\text{base}}$ | 3000 nodes | | |

*Initial conditions:* $[\text{ROS}] = 0$, $[\text{AQP4}] = 1$, $[\text{AQP4}_{pv}] = 1$, $[\text{AQP1}] = 0$, $\text{ClearanceFrac} = 1$, $W = 0$.

#### S2.5 Astrocyte population heterogeneity

In the homogeneous condition every astrocyte carries the same parameter values. In the heterogeneous condition each astrocyte draws independently from a uniform interval centred on that value. This per-cell draw is the only source of variability in the model.

| Parameter | Homogeneous | Heterogeneous | Spread |
|---|---|---|---|
| $k_{15}$ | 0.012 | $0.012 + U(-0.006, 0.006)$ | $\pm 50\%$ |
| $k_{16}$ | 0.0015 | $0.0015 + U(-0.0007, 0.0007)$ | $\pm 47\%$ |
| ROS threshold | 0.55 | $0.55 + U(-0.15, 0.15)$ | $\pm 27\%$ |
| Edema threshold | 0.45 | $0.45 + U(-0.12, 0.12)$ | $\pm 27\%$ |
| Death threshold | 2.0 | $2.0 + U(-0.8, 0.8)$ | $\pm 40\%$ |

| Parameter | Homogeneous | Heterogeneous | Spread |
| --- | --- | --- | --- |
| Area death ceiling | 5000 nodes | $5000 + U(500, 1000)$ nodes | +10 to 20% |

#### S2.6 Coupling between the ODE and spatial models

| Item | Implementation |
| --- | --- |
| Endothelial coupling | Two-way. Each endothelial agent reads the mean EV field beneath it; the resulting tight-junction state alters chemotactic motility, which changes the field that agent subsequently samples. |
| Astrocyte coupling | One-way. Astrocytes read field values and do not feed back into them. |
| VEGF and MMP in the spatial model | Prescribed ramps entering the endothelial ODE, not states of the closed loop of Section 2.6. MMP enters tight-junction loss as $-k_{\mathrm{MMP}}\,\mathrm{MMP}\,P_i$ with $k_{\mathrm{MMP}} = 0.3$. |
| Astrocyte area rule | $A_{\mathrm{target}} = A_{\mathrm{base}} + \max(0, \alpha_W W)$; removal when area exceeds the ceiling in S2.5. |
| GBM division | Cycle timer initialised $U(0, 1)$; base rate 0.01, oxygen boost 0.015, division threshold 0.7. |
| Pericytes | Static; no motility or division rule. |

**Authors: the bifurcation analysis needs its own entry here.** Figure 5 reports a saddle-node in $\beta$ and the fold values $\beta_{\mathrm{fold}}$, but $\beta$ appears in none of the model XML files, so those results come from separate ODE code. That code, its continuation method, step size, tolerance and starting point should be named in Methods and deposited with the XMLs, or Figure 5 cannot be reproduced from the archived material.
